# Metastable Helices Balance Interactions and Fluidity in Biomolecular Condensates

**DOI:** 10.64898/2026.12.01.770446

**Authors:** Takao Yoda, Cheng Tan, Ai Niitsu, Naoya Tochio, Haeri Im, Takanori Kigawa, Yuichi Shichino, Shintaro Iwasaki, Yuji Sugita

## Abstract

Biomolecular condensates play essential cellular roles but can also precede irreversible pathogenic aggregation. Their functions depend on a balance between interactions that stabilize condensates and mobility that maintains their fluidity and facilitates dissolution. However, the molecular mechanisms governing this balance remain poorly understood. Hero (heat-resistant obscure) proteins are a class of proteins that act as molecular shields to prevent aberrant protein aggregation. Here, using Hero proteins as a model, we investigate how transient secondary structures in intrinsically disordered proteins regulate client condensate properties. Circular dichroism spectroscopy, NMR spectroscopy, and all-atom molecular dynamics simulations of single-chain Hero7, Hero9, and Hero11 revealed that only Hero9 forms a metastable α-helix in solution. Coarse-grained simulations of polyglutamine (polyQ) condensates with different helix lengths of Hero9 revealed two competing effects of helix formation on Hero9’s anti-condensation function. A long α-helix enhances Hero9–polyQ interactions both in solution and within condensates, whereas an excessively long helix reduces Hero9 mobility and condensate fluidity. Thus, metastable helices in Hero9 provide a balance between client interactions and molecular mobility. Our results suggest that transient secondary structures in intrinsically disordered proteins can tune condensate properties through an interaction–fluidity trade-off, providing a molecular principle for understanding the dynamic regulation of biomolecular condensates.

**TOC graphic:** 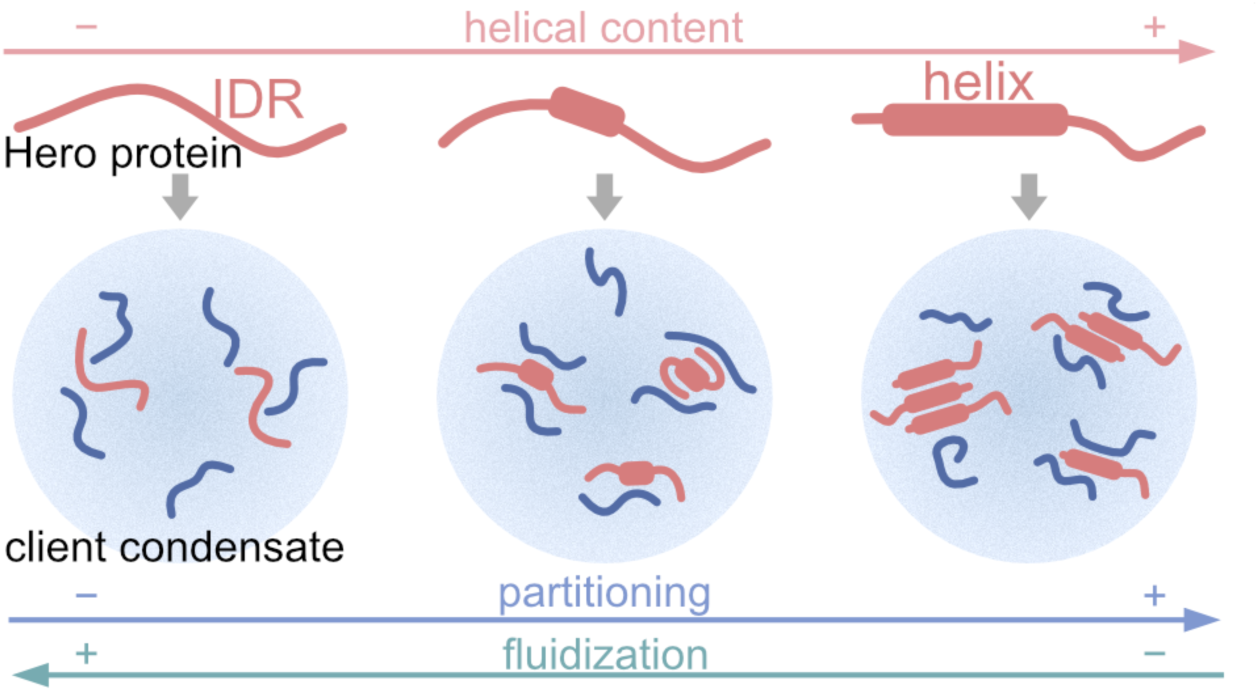

## Introduction

In living cells, macromolecular condensates arise through liquid–liquid phase separation (LLPS) and support diverse functions, such as stress responses, intron processing, and transcriptional regulation.^1-6^ Intrinsically disordered proteins (IDPs)^7,8^ frequently participate in LLPS and serve as key macromolecules for dynamic multivalent interactions. However, they are also implicated in neurodegenerative disorders, where droplet aging can trigger transition into irreversible aggregates or amyloid deposits.^9-12^ Condensate properties are determined not only by the interactions that promote and stabilize condensation, but also by the molecular mobility that maintains fluidity and facilitates dynamic dissolution. Excessively strong or persistent interactions can reduce condensate fluidity, potentially driving maturation toward irreversible aggregates. Thus, understanding how molecular interactions balance with condensate fluidity is key to uncovering the mechanisms behind condensate formation, dissolution, and pathological maturation. Although intrinsically disordered regions (IDRs) lack stable tertiary structures, they are not always fully random coils.^13^ Transient secondary-structure elements within IDPs can modulate intermolecular interactions and molecular mobility, thereby influencing droplet formation, dynamics, and aggregation.^14,15^

Organisms possess molecular chaperones that prevent pathological protein aggregation and amyloidogenesis.^16^ Recently, a distinct class of IDPs in non-extremophile animals, termed Heat-resistant obscure (Hero) proteins, was found to exhibit such protective activity. Hero proteins are disordered proteins with high expression levels, large net charge, and relatively high hydrophilicity.^17,18^ They remain soluble even after boiling at 95 °C and lack any known functional motifs or domain sequences. They stabilize diverse client proteins and inhibit pathogenic aggregation under various stresses, including elevated temperatures, desiccation, and exposure to organic solvents.^17^ Interestingly, the client spectrum of each Hero protein is restricted, and no universal "super Hero" has been identified. Furthermore, several Hero proteins promote the aggregation of proteins outside their protective spectrum.^17^ Together, these findings suggest that Hero proteins act through protein-specific mechanisms, likely reflecting a delicate balance between interactions with clients and the maintenance of molecular mobility.

While more than 400 potential Hero proteins have been identified, the molecular mechanisms underlying their anti-aggregation activities remain largely unclear.^17,18^ Tsuboyama *et al.* showed that amino acid composition and chain length are key to the activity of Hero7 and Hero11, both positively charged, despite having completely different primary sequences.^17^ Using FRET analysis, Lam *et al.* demonstrated that Hero11 induces extended conformations in a pathological TDP-43 LCD mutant.^19^ In a previous coarse-grained (CG) molecular dynamics (MD) simulation study, we proposed that both attractive Hero11–TDP-43 LCD interactions and repulsive Hero11–Hero11 interactions play essential roles in this activity.^15^ Moreover, recent all-atom MD simulations showed that Hero11 preferentially targets the helical region in TDP-43 LCD, disrupting the inter-chain helix-helix interactions critical for droplet formation.^20^ Together, these observations indicate that the anti-aggregation activity of Hero proteins cannot be understood solely in terms of the strength of Hero-client interaction; how these interactions affect the structure and dynamics of the client-rich condensate may also matter.

Here, we investigate the anti-aggregation or anti-condensation mechanisms of Hero proteins, focusing on how transient secondary structure modulates the balance between molecular interactions and condensate fluidity. Because bioinformatics or machine-learning predictions of transient secondary structures in IDPs or IDRs remain difficult, experimental measurement has been essential for understanding the molecular mechanisms of Hero protein function. We investigate the structural ensembles of Hero7, Hero9, and Hero11 using circular dichroism (CD), NMR spectroscopy, and multi-scale MD simulations. By benchmarking all-atom MD force fields against experimental CD helicity profiles, we identify the most reliable force field that captures a distinct, transient α-helix in Hero9. Focusing on Hero9 and its client polyglutamine (polyQ), we then perform CG simulations to examine how α-helix formation affects their intermolecular interactions and condensate propensities. Metastable α-helices in Hero9 enhance Hero9-polyQ interactions and their non-specific binding, but excessive helix stabilization impairs molecular mobility within the condensate. These counteracting effects suggest that transient secondary structure fine-tunes condensate dynamics by balancing intermolecular interactions against fluidity inside the condensate, providing a molecular basis for the client-specific condensate regulation.

## Results

### Helical structures of Hero proteins from machine learning predictions and CD measurements

We first compared the global nature of the amino-acid sequences of Hero7, Hero9, and Hero11 (Figure 1a). They differ markedly in chain length (59, 83, and 99), net charge (+10, −14, and +23), and hydrophobicity (Kyte-Doolittle hydropathy: −2.04, −0.79, and −0.80).^21^ Notably, Hero7 is the most hydrophilic, with 28 charged residues accounting for nearly half (47.5%) of its sequence. Hero9 is noticeably more hydrophobic (32.5% hydrophobic residues) with a net negative charge (−14). Together, these three variants represent a diverse subset of naturally occurring Hero proteins.

**Figure 1.**
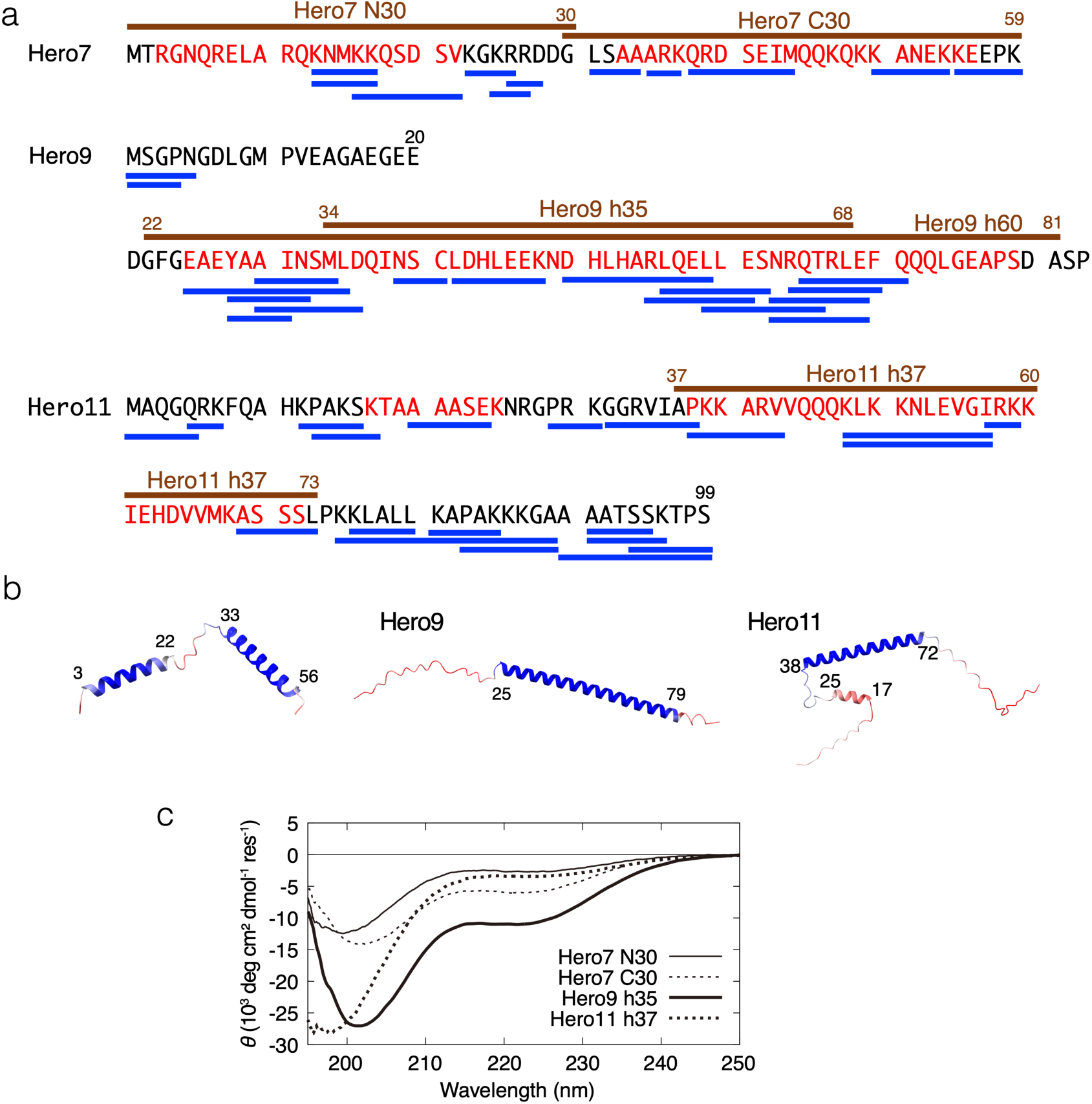
Sequences and predicted structures of Hero proteins and CD spectra of Hero-derived peptides. (a) Full amino-acid sequences of Hero7, 9, and 11. Residues predicted to be α-helical by AlphaFold2 are colored in red. Blue lines indicate mammalian short linear motifs (SLiMs) identified by the Eukaryotic Linear Motif (ELM) search website. The brown lines represent the sequences of the Hero-derived peptides we studied. (b) Conformation of Hero7, 9, and 11 predicted by AlphaFold 2. The predicted local distance difference test (pLDDT) scores are indicated using color gradients, with residues having pLDDT ≥ 90 shown in blue and those having pLDDT < 50 shown in red. (c) CD spectra of Hero-derived peptides at room temperature (25 °C). Thin solid line: Hero7 N30, Thin dotted line: Hero7 C30, Thick solid line: Hero9 h35, and Thick dotted line: Hero11 h37 peptides.

Then we assessed the structural propensities of these Hero proteins using two complementary computational tools: IUPred3^22^ and AlphaFold 2.^23^ IUPred3 classified nearly the entire sequences of Hero7, Hero9, and Hero11 as intrinsically disordered (Figure S1), whereas AlphaFold 2 identifies discrete α-helical region(s) (Figure 1b). This apparent discrepancy likely reflects AlphaFold 2’s training bias toward folded protein structures. However, these predictions also show some similarities: regions modeled as helical by AlphaFold 2 consistently display lower disorder scores in IUPred3 for Hero9 and Hero11. This alignment strongly suggests the presence of transient helix formation within Hero proteins.

Next, to investigate the secondary structure of the predicted α-helical regions, we measured CD spectra of four Hero-derived peptides designed around these regions (Figure 1a): Hero7 N30, Hero7 C30, Hero9 h35, and Hero11 h37, where the trailing numbers represent their chain lengths. The α-helical content was quantified from the CD spectra (Figure 1c) measured at room temperature (25 °C) with the peptide samples dissolved in phosphate-buffered saline. Mean residue molar ellipticities at 222 nm or over the range of 195–250 nm were used to estimate α-helical content.^24-27^ Table 1 shows the α-helical contents estimated using two formulae^28,29^ and the BeStSel web server^30,31^. Hero9 h35 shows the highest helical content among the Hero-derived peptides, followed by Hero7 C30. Nevertheless, all estimates are below 30%, indicating low population or transient secondary structures.

**Table 1.** The α-helical contents of Hero-derived peptides evaluated from gREST MDs and CD.

| **Molecule** | **Amber99SBws-STQ<sup>\*</sup>** | **Charmm 36m<sup>\*</sup>** | **Amber14SB + TIP4P-D<sup>\*</sup>** | **CD<sup>†</sup>** | **CD<sup>‡</sup>** | **CD<sup>§</sup>** | **AGADIR<sup>\*\*</sup>** |
|---|---|---|---|---|---|---|---|
| Hero7 N30 | 8.3% (±0.7%) | 2.5% (±1.6%) | - | 1% | 9% | 4% | 2.9% |
| Hero7 C30 | 8.5% (±0.6%) | 3.7% (±1.1%) | - | 12% | 17% | 11% | 13.0% |
| Hero9 h35 | 23.2% (±2.0%) | 2.6% (±1.2%) | 11.3% (±2.6%) | 29% | 30% | 19% | 1.5% |
| Hero9 h60 | 10.0% (±1.2%) | - | - | - | - | - | 2.2% |
| Hero11 h37 | 4.7% (±0.5%) | 0.2% (±0.1%) | 0.8% (±0.2%) | 4% | 10% | 5% | 4.9% |

<sup>\*</sup> The α-helix assignment was done by DSSP. *T* = 300 K. Shown in parentheses are standard errors.
<sup>†</sup> The α-helical content (*f*<sub>H</sub>) was evaluated using 30300 *f*<sub>H</sub> = – 2340 – *θ*<sub>222</sub>, where *θ*<sub>222</sub> is the mean residue ellipticity at 222 nm.<sup>28</sup>
<sup>‡</sup> The α-helical content was evaluated by the method in reference 29 from *θ*<sub>222</sub>.
<sup>§</sup>The α-helical content was evaluated by the BeStSel web server from the CD spectrum from 195 to 250 nm.
<sup>\*\*</sup> Evaluated by pyagadir (https://pypi.org/project/pyagadir/), which implements the AGADIR model of α-helix formation

### All-atom MD simulations of Hero proteins and Hero-derived peptides in solution

We conducted 1-μs all-atom conventional MD (cMD) simulations of full-length Hero proteins at 300 K using two widely used force fields: Amber99SBws-STQ^32,33^ and CHARMM36m.^34^ Starting from the AlphaFold 2-predicted conformations, we monitored the fluctuation and fragility of the α-helical regions (Figures S2 and S3). The two force fields yielded significantly different results: the α-helix remained largely intact under CHARMM36m but unfolded rapidly under Amber99SBws-STQ. Consistent with this instability, Amber99SBws-STQ produced broader backbone (*φ*, *ψ*) distributions for α-helix-forming residues (Figure S4a,b), indicating larger conformational fluctuations. Since Amber99SBws-STQ modifies protein-water interactions via a 1.1-fold scaling factor (NBFIX)^32,35^, we performed an additional simulation of Hero9 without this scaling. The resulting (φ, ψ) distribution (Figure S4c) remained essentially indistinguishable from that obtained with the scaled force field, demonstrating that the differences in the helix fluctuation with different force fields do not result from the NBFIX scaling.

Although the 1-μs cMD simulations revealed strong force-field sensitivity, this timescale is insufficient to assess which parameter set best captures the conformational ensembles of Hero proteins. To overcome the sampling limitation, we applied generalized replica exchange with solute tempering (gREST)^36,37^ to Hero9 h35. In gREST simulations, we selected Hero9 h35 as the solute region, and each replica has a different solute-region temperature that is exchanged between replicas (Figures S5, S6 and Table S2). Additionally, we examined Amber14SB+TIP4P-D, a combination of Amber ff14SB^38^ and TIP4P-D water model^39^, which is known for successfully reproducing the secondary chemical shifts and the SAXS profile of the N-terminal IDR of ChiZ.^40^

From the 300-K gREST trajectories, we evaluated residue-specific α-helix propensities of Hero9 h35 across the three force fields (Table 1 and Figure 2). While all three force fields showed similar trends in the positions of α-helices along the primary sequences (Figure 2a-c), the overall helicity varied markedly: Amber99SBws-STQ and CHARMM36m yielded the highest and lowest helical contents, respectively. Notably, only the averaged helicity from Amber99SBws-STQ (23.2%) falls within the experimental CD range (19-30%), whereas the other two are below this range. We have also calculated the CD spectra of the peptides from the gREST trajectories using SESCA and the DS5-4SC1 basis set^41^, which takes side-chain effects into account and is recommended for loop conformations (Figure 2d). Consistent with the helicity estimates, the mean residue molar ellipticity at 222nm predicted with Amber99SBws-STQ showed the closest agreement with experiment. The peak heights near 200 nm in the predicted CD spectra also depend on the force field. The negative peak is slightly higher with CHARMM36m than with the other two force fields. Finally, solution NMR secondary chemical shifts (13Cα and 1Hα)^42,43^ confirmed this structural model. Although only partial assignments could be obtained due to significant signal overlap (Figure S7), the obtained secondary shifts indicate higher helical propensity in the C-terminal segment (from His53 onward) than the N-terminal half (Figure 2e), in agreement with the Amber99SBws-STQ gREST ensemble.

**Figure 2.**
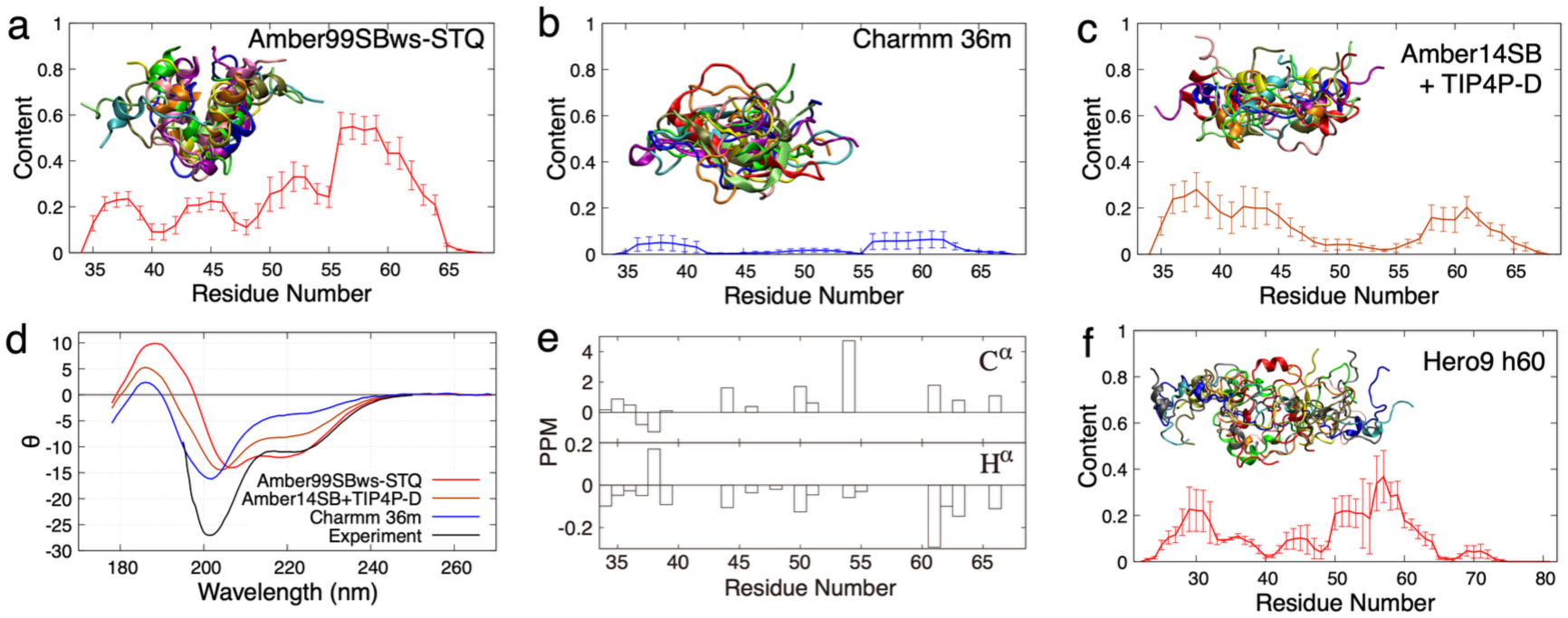
The α-helix formation of Hero9-derived peptides evaluated by gREST MDs and NMR. (a-c, f) The α-helical content of Hero9 h35 (a-c) and h60 (f) evaluated from gREST MDs as functions of the residue indices at 300 K. The force fields are Amber99SBws-STQ in (a) and (f), CHARMM36m in (b), and Amber14SB + TIP4P-D in (c). Error bars represent standard errors. Ten randomly selected conformations from the gREST 300-K trajectory are shown in the inset. (d) CD spectra of Hero9 h35 predicted from gREST data. The experimental CD spectrum is also shown for comparison. The unit of mean residue ellipticity (θ) is 10^3^ degree cm^2^ dmol^-1^. Predicted spectra were obtained by SESCA using the DS5-4SC1 basis set. (e) ^13^C^α^ and ^1^H^α^ secondary chemical shifts of Hero9 h35. The observed chemical shifts were subtracted by the random coil chemical shifts that depend on amino-acid sequence and temperature. The absence of the bar at a residue indicates that we could not obtain the value for the residue. Residues are numbered according to their positions in the full-length Hero9 in (a-c, e, f).

We also performed gREST MD simulations of Hero7 N30, C30, Hero9 h60, and Hero11 h37 (Figure 1a). The α-helical content depends on the force field, while the three force fields showed similar trends in the positions of α-helices along the primary sequences (Table 1 and Figures S8, S9). The root-mean-square deviation of the evaluated α-helical content from the experimental values (estimated by the BeStSel server) is 3.3%, 9.3%, and 6.2% for Amber99SBws-STQ, CHARMM36m, and Amber14SB+TIP4P-D, respectively. Therefore, Amber99SBws-STQ best reproduces, on average, the helical content of Hero proteins, a group of highly charged, hydrophilic IDPs.

### Intramolecular interactions in Hero9 h35 stabilize transient helical structures

What makes Hero9 h35 more helical than the other Hero-derived peptides? Local interactions between spatially proximal side chains can stabilize a helix. In the AlphaFold 2 structure, two salt bridges between Arg55 and Glu58 and between Glu61 and Arg64 are predicted. In the gREST simulations, they are found for 43.9 ± 4.7 % and 20.4 ± 3.8 % of snapshots, respectively. Hero9 h35 with these salt bridges shows higher probabilities of helix formation (Figure S10).

We also tested whether the amino acid sequence alone could account for the helical content of Hero-derived peptides using AGADIR^44-46^, an algorithm based on helix-coil transition theory (Table 1). For peptides derived from Hero7 and Hero11, the AGADIR-predicted helical contents aligned well with values derived from CD and gREST. However, the AGADIR result for Hero9 h35 is significantly smaller than the experimental value. This discrepancy indicates that the sequence alone cannot fully explain the elevated helical content of Hero9 h35, pointing instead to stabilization by nonlocal interactions or transient tertiary contacts.

From the gREST of Hero9 h35 with Amber99SBws-STQ, we evaluated the number of nonlocal inter-residue contacts formed by each residue in helical and non-helical conformations. Here, we define an inter-residue contact as nonlocal if |*i* -*j*| > 4, where *i* and *j* are the residue IDs of the contacting residues. Hydrophobic residues, including Leu56, Leu59, and Leu60, have non-local contacts when α-helices form (Figure S11b). In contrast, Hero9 h60 shows a lower helical content than Hero9 h35 (Table 1 and Figure 2f). Interestingly, transient helical structures seem to be stabilized by non-local contacts among hydrophilic residues (Figure S12b). We will discuss this difference between Hero9 h35 and Hero9 h60 in relation to the net charges of these two peptides (see Discussion).

### Impact of the Hero9 helix formation on the interaction with client proteins by coarse-grained MDs

Having characterized the helical propensity of Hero9, we next examined its impact on anti-aggregation activity. Previous experiments showed that Hero9 suppresses the aggregation of GA50 (50 Gly-Ala repeats) and HTTQ103 (containing a 103-residue polyQ stretch)^17^. Because Hero proteins are expected to act within dense, client-rich assemblies prior to or during pathological transition, we performed CG MD simulations using the HPS potential.^47,48^ This framework enables us to capture the multi-chain phase behavior and condensation propensities of Hero9 in the presence of polyQ clients.

To explore how secondary structure impacts the anti-aggregation function of Hero9, we modeled it as either a folded, AlphaFold 2-predicted structure (Hero9-AF) or a fully disordered chain (Hero9-IDP). Phase diagram analysis revealed that while polyQ alone forms a stable condensate at 280 K (Figure 3a), neither Hero9-AF nor Hero9-IDP self-aggregates, due to strong electrostatic repulsion (Figure S13). Crucially, mixing both Hero9-AF and Hero9-IDP with polyQ dissolves the condensate (Figure 3a, 3b), effectively lowering the system’s critical temperature (*T_c_*) from ∼307 K to ∼275 K (Figure 3a) and demonstrating that both Hero9 variants act as potent condensate disruptors. To probe the underlying interaction mechanism, we further analyzed the systems at a lower temperature (260 K, Figure 3c-g). We found that Hero9-AF, with its higher helical content, shows a greater tendency to partition into the polyQ condensate than the fully disordered Hero9-IDP (Figure 3e). This suggests that helical structures enhance distribution into the client-rich phase, a finding consistent with our previous work on Hero11.^15^

**Figure 3.**
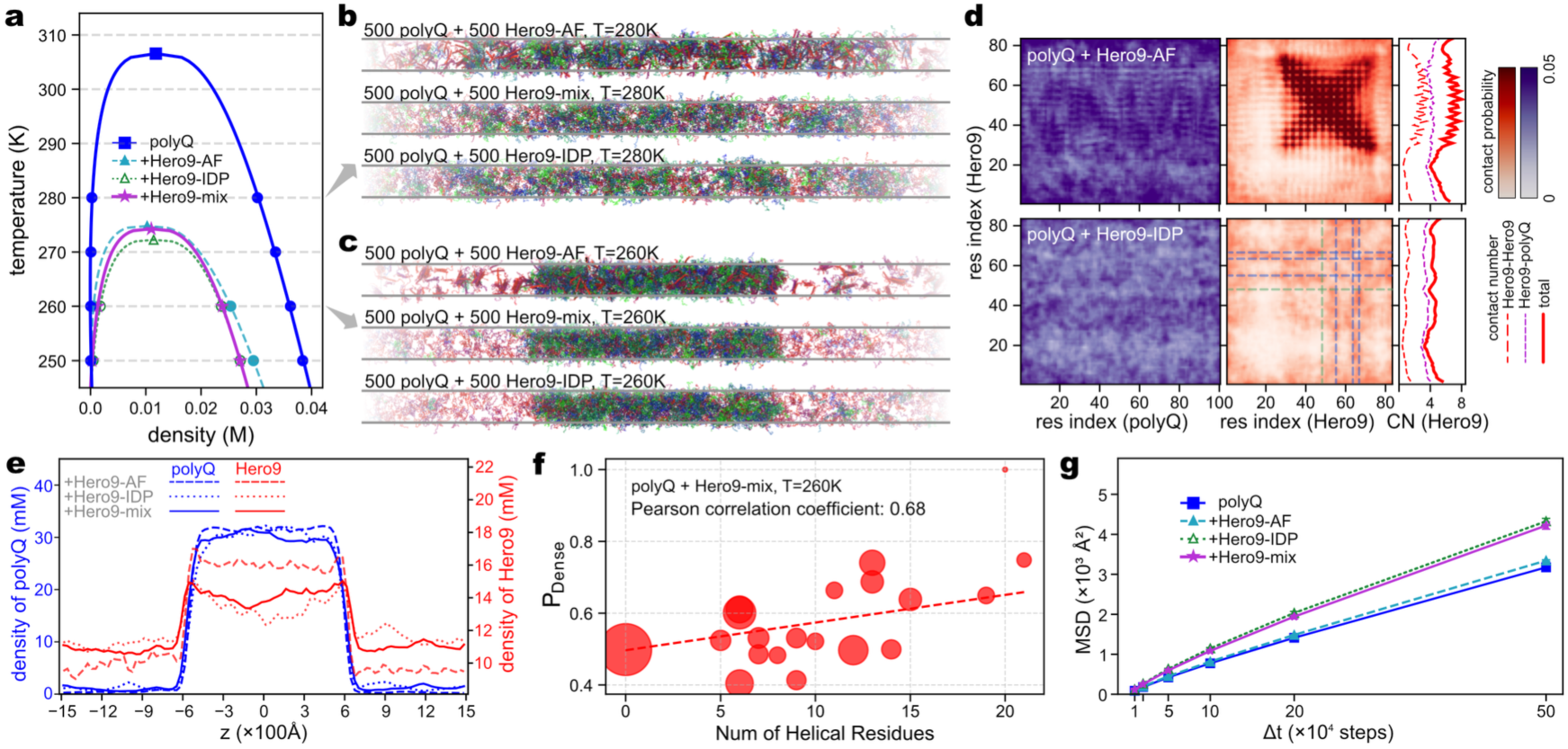
Residue-level coarse-grained MD simulations of Hero9 and its client polyQ. Hero9 was modeled using three distinct structural ensembles: the AlphaFold-predicted structure (Hero9-AF), a fully intrinsically disordered chain (Hero9-IDP), or a heterogeneous mixture of secondary structures (Hero9-mix), while polyQ was modeled as fully IDP. (a) Phase diagrams for monotypic polyQ (blue) and for mixtures of polyQ with Hero9-AF (cyan, dashed line), Hero9-IDP (green, dotted line), and Hero9-mix (magenta). Circles represent the coexistence densities measured from simulations, while the square, triangle, and star symbols denote the corresponding fitted critical points (see Methods). (b) Snapshots of the polyQ/Hero9-AF (top), polyQ/Hero9-mix (middle), and polyQ/Hero9-IDP (bottom) mixture systems at 280 K. (c) Same as (b), but at 260 K. (d) Hero9-polyQ and Hero9-Hero9 inter-chain contact maps for the polyQ/Hero9-AF and the polyQ/Hero9-IDP systems at 260 K. The line graphs show the average number of contacts per residue in Hero9. (e) Density profiles of polyQ (blue) and the respective Hero9 variants (red) in the AF, IDP, and mix systems at 260 K. (f) Partitioning of different Hero9 conformers from the ‘mix’ ensemble into the polyQ-rich condensate. The probability of a Hero9 conformer being inside the condensate is plotted against the length of its helical region. The size of each data point is proportional to the population of that conformer in the simulation. The red dashed line represents a weighted linear fit to the data. (g) Mean squared displacement (MSD) of polyQ chains as a function of time lag (Δt). The analysis is shown for the monotypic polyQ system (blue) and for mixtures with Hero9-AF (cyan, dashed line), Hero9-IDP (green, dotted line), and Hero9-mix (magenta).

After examining the two conformational extremes (Hero9-AF and Hero9-IDP), we next sought to capture a more realistic, heterogeneous ensemble guided by our all-atom findings (Figure 2). Specifically, we constructed a heterogeneous system, termed "polyQ + Hero9-mix", comprising 500 Hero9 molecules whose secondary structures were sampled directly from the 300-K gREST trajectory of Hero9 h60 (Figure S14). We identified 20 representative helix-formation patterns via k-means clustering (*s_n_*, for *n* = 1, …, 20), each assigned a corresponding probability (*p*(*s_n_*)). The number of molecules for each chain type was determined as *N_sn_* = 500 ⋅ *p*(*s_n_*). Simulations of the “mix” system were performed under the same conditions as those for the polyQ + Hero9-AF and polyQ + Hero9-IDP systems.

Reflecting its structural heterogeneity, the Hero9-mix ensemble exerted an intermediate effect on the phase behavior of polyQ, yielding a critical temperature (*T_c_*) that fell between those of Hero9-AF and Hero9-IDP (Figure 3a). Protein density profiles revealed that Hero9-mix partitions into the condensate more effectively than Hero9-IDP but less than Hero9-AF (Figure 3e). This quantitative hierarchy confirms that helical structure promotes the penetration of Hero9 into the client-rich phase. To investigate this further, we quantitatively examined the relationship between the helical content (the number of residues with α-helical secondary structure) of each conformation in the Hero9-mix ensemble and its probability of being found within the condensate. We found a positive correlation: longer helical segments increased the likelihood of a Hero9 conformer partitioning into the condensate, likely by providing a higher density of favorable interactions with polyQ (Figure 3f).

Beyond these static properties, we analyzed the impact of Hero9 on the dynamics of the polyQ condensate (Figure 3g). While Hero9-IDP significantly enhanced the diffusion of polyQ chains, the extensive helical structure of Hero9-AF resulted in only a marginal increase in mobility. The Hero9-mix exerted an intermediate effect on polyQ diffusion that was quantitatively much closer to that of Hero9-IDP.

### Two interaction modes between Hero9 helices and polyQ in the condensate

To examine how helix formation affects direct Hero9–polyQ interactions, we analyzed inter-chain contacts of residues near Hero9-mix’s helices (Figure S15b), using Type 6 (the sixth most abundant chain type in Hero9-mix) as a representative example (Figure 4a). Type 6 contains a single helix in the region identified as most helical in our atomistic gREST simulations. Because the helix occupies part of the space around a helical residue and its neighbors, it reduces the volume accessible to polyQ there. This self-volume effect lowers the inter-chain contacts of helical residues and thus opposes the overall strengthening of Hero9–polyQ interactions by helix formation shown above. This strengthening instead appears at the non-helical residues flanking the helix, which form more contacts with polyQ than in the fully disordered reference (Type 1, purple dashed line in Figure 4a). In the simplest picture, polyQ interacts directly with the exposed helix surface ("naked-helix mode", Figure 4b).

**Figure 4.**
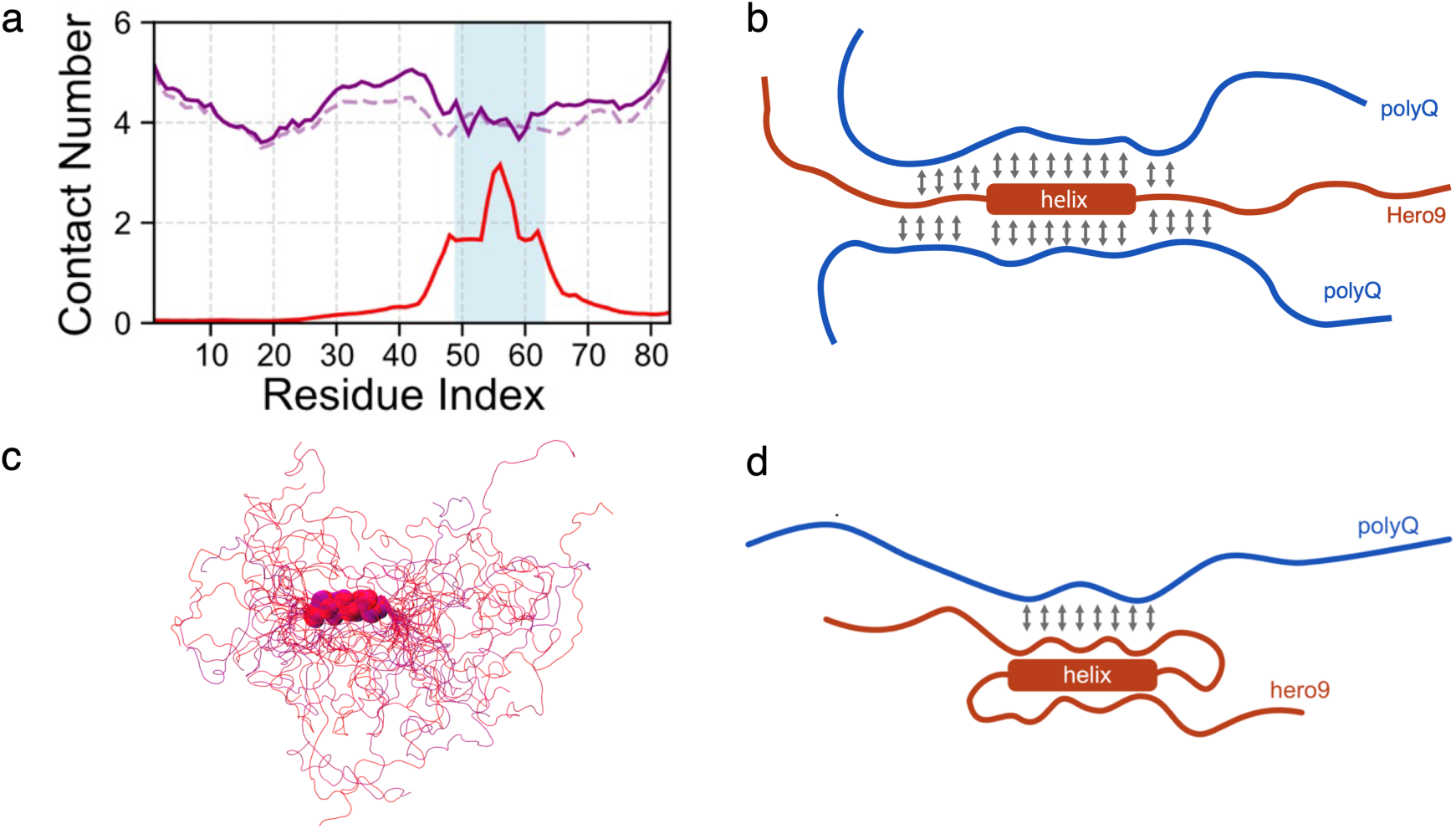
Inter-residue interactions of Hero9 molecules with a short helix within the polyQ condensate observed by CG MD of the polyQ + Hero9-mix system. (a) The number of inter-residue contacts per residue. The horizontal axis represents the residue index of Hero9. Hero9-polyQ inter-residue contacts were counted for type 6 (purple solid line) and type 1 (*i.e*., fully disordered Hero9, purple dashed line). The helical residues in type 6 are shaded in light blue. The red line represents the number of intra-chain contacts with helical residues. We excluded residue pairs with |*i* – *j*| ≤ 4 from this intra-chain analysis, where *i* and *j* are residue indices of the contacting residues. (b) Cartoon of the naked-helix mode of interaction between partially helical Hero9 and polyQ. Because of favorable interaction between the helix and polyQ chains, non-helical residues in Hero9 adjacent to the helix can be expected to have more contacts with Gln than each helical residue has. (c) Snapshots of type-6 Hero9 conformations observed in the CG MD. We superposed the helices (shown in sphere representation) in the conformations. (d) Cartoon of the wrapped-helix mode of interaction between partially helical Hero9 and polyQ.

However, the helix tends to be loosely wrapped by the neighboring non-helical regions (Figure 4c and red line in Figure 4a), which are more hydrophobic than Gln in polyQ under the HPS model. For many chain types, the intra-chain contacts a non-helical residue forms with helices correlate positively with its contacts with polyQ (Figure S15c), indicating that polyQ also engages the non-helical regions that wrap around the helix ("wrapped-helix mode", Figure 4d).

Within the wrapped-helix mode, the self-volume effect and the wrapping-mediated interaction are intertwined and intricately coupled, precluding a clean separation of their relative contributions. In either mode, the local concentration of Hero9 residues allows a single polyQ chain to contact the helix and the surrounding disordered residues simultaneously, so that contacts lost to the self-volume effect are compensated for, or even outweighed, by these combined interactions. We therefore conclude that Hero9 engages polyQ through both naked- and wrapped-helix modes. We next characterized the direct helix–polyQ contacts underlying the naked-helix mode at higher resolution using atomistic simulations of a Hero9 helical peptide with polyQ in dilute solution.

### Amphipathic helices in Hero9 can interact with its hydrophilic clients

The CG MD simulations suggest that metastable helices in Hero9 can modulate Hero9-client interactions within condensates. To further explore the potential role of helix formation in Hero9, we performed a gREST simulation containing a 13-residue Hero9-derived peptide (Hero9 h13) and a 13-residue polyglutamine peptide (Q13) using the Amber99SBws-STQ force field. Hero9 h13 corresponds to the most helical region (Asn49 to Glu61) of Hero9 h35 and h60 and contains four Leu residues that make the helix amphipathic. We performed two sets of gREST MD, in one of which we applied backbone dihedral-angle restraints to maintain the Hero9-h13 helical structure. The resultant helicities of Hero9 h13 are shown in Figure S16f.

Visual inspection of “dimer” conformations suggested that the helical Hero9 h13 tends to interact with Q13 with its hydrophobic face of the helix (Figure S17a). Consistently, per-residue contact analysis indicates that the hydrophobic surface contacts Gln residues in Q13 more frequently than the other face when Hero9 h13 is helical (Figure S17b). Solvent-accessible surface area (SASA) analysis further shows that SASA of the hydrophobic face decreases more than that of the hydrophilic face upon association with Q13 (Figure S18). These results indicate that the hydrophobic surface of the Hero9 amphipathic helix can be utilized to interact with hydrophilic client proteins. The helical contents of Q13 (Figure S17c) suggest that helix formation in Hero9 slightly increases the helicity of polyglutamine chains.

## Discussion

Our experiments and simulations have revealed that Hero9 transiently forms α-helices that modulate its interactions with client proteins. In our atomistic simulations, the helix-forming region was stabilized by nonlocal intrachain interactions. We consider that the observed differences between the two Hero9-derived peptides (h35 and h60) can be attributed to their net charges. Specifically, the smaller net negative charge of Hero9 h35 reduces intramolecular electrostatic repulsion and promotes a more compact conformation (Figure S19), which in turn increases the hydrophobic contacts that stabilize the helix. We also note that even without such compaction, Hero9 h60 still exhibits moderate helicity (∼10%) supported by nonlocal intramolecular interactions involving hydrophilic residues, and this behavior might more closely reflect the nature of the full-length Hero9. The sequence conservation in the helix-forming regions among vertebrate Hero9 homologs (Figure S16a), together with their overlap with predicted short linear motifs (SLiMs)^49^ shown in Figure 1a, further suggests that metastable helix formation in Hero9 is functionally relevant.

While these transient helices tune how Hero9 engages its clients, a second feature of Hero9, its large net negative charge, likely governs what happens once it is bound. Our CG simulations show that Hero9 suppresses polyQ phase separation. We previously found that electrostatic repulsion among highly charged Hero11 molecules regulates TDP-43 condensation^15^, and a similar mechanism likely operates here: by binding polyQ, Hero9 introduces substantial negative charge into the condensate, and the resulting intermolecular repulsion counteracts polyQ self-association. Because a large net charge is a common feature of Hero proteins, such electrostatic repulsion may represent a general mechanism by which Hero proteins maintain client fluidity of the client condensate and prevent their maturation into aggregates.

This repulsion-based mechanism, however, assumes that Hero9 partitions into the polyQ condensate, which requires favorable Hero9–polyQ interactions. Here, the transient helices come into play: both Hero9 partitioning and Hero9–polyQ contacts increase with Hero9 helicity, indicating that transient helix formation strengthens interactions with clients presumably through the naked-helix mode and the wrapped-helix mode. At the atomistic resolution, the naked-helix mode involves preferential contacts between polyQ and the hydrophobic face of the amphipathic Hero9 helix. Notably, these interactions do not require coiled-coil formation, which has been reported in IDP-based droplet formation.^14,50-52^ Instead, the metastable helix provides a dynamic hydrophobic interaction surface that can accommodate both helical and disordered polyQ conformations (see Figure S17a).

More extensive helix formation, however, is not necessarily beneficial. The long, stable helix in Hero9-AF enhances Hero9–Hero9 interactions and reduces the fluidizing effect of Hero9, presumably because these attractive interactions partially compensate for electrostatic repulsion discussed above. In reality, however, Hero9 has much lower helicity than Hero9-AF. Transient helix formation can therefore strengthen Hero9–polyQ interactions and promote Hero9 partitioning without substantially compromising condensate fluidity. Thus, efficient anti-aggregation activity appears to require a balance between local structural order and conformational disorder (Figure 5).

**Figure 5.**
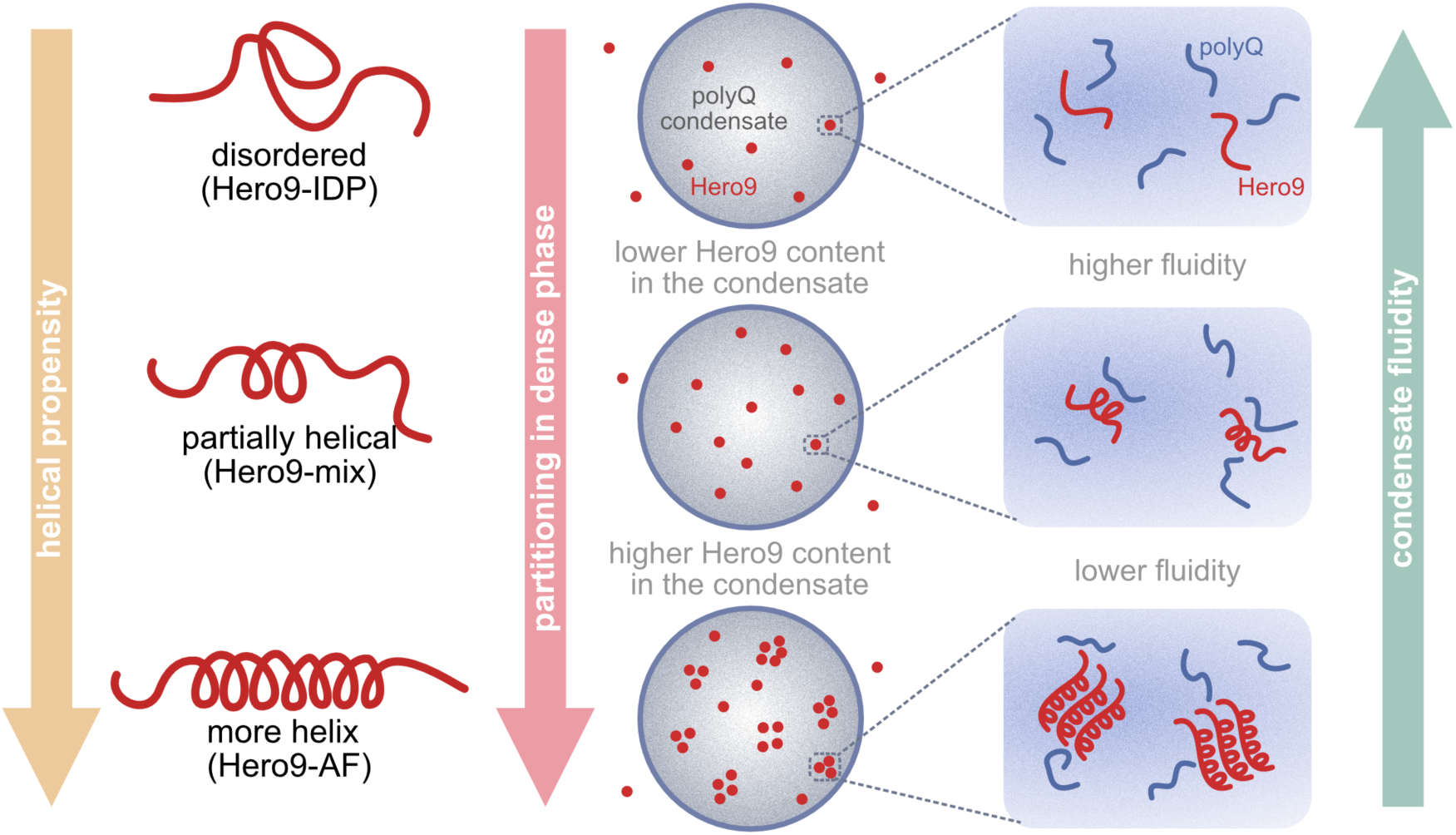
Summary of the effects of metastable helix formation of Hero9 on the polyQ client droplet and intermolecular interactions that we propose based on the present study. Hero9 penetrates polyQ droplets and exerts the condensation-suppression effect by electrostatic repulsion among Hero9 molecules. Hero9 penetration also increases the fluidity of polyQ within the condensate. Helix formation increases the partitioning of Hero9 in the condensate, presumably strengthening the condensation suppression. However, too-stable long helix formation eliminates the droplet-fluidizing effect of Hero9, increasing the risk of irreversible aggregation.

The Hero-specific helicities can also provide a possible basis for the moderate client specificity of Hero proteins. Compared with Hero11 and TDP-43, the best-characterized Hero–client pair, Hero9 has higher helicity, while its client polyQ has much lower sequence complexity. TDP-43 contains an α-helix that serves as an interaction hub for condensate formation^14,50,53,54^, and Hero11 preferentially targets this helix.^20^ PolyQ lacks such localized hotspots, and Hero9 interacts with it more uniformly along the chain (Figure 3d). In other words, the structured element that anchors the interaction resides in the client for Hero11−TDP-43 but in the Hero protein for Hero9−polyQ. We therefore propose that Hero proteins share a common mechanism rooted in the electrostatic repulsion arising from their large net charge, whereas sequence-dependent local structures, in either the Hero protein or its client, tune client recognition. In this view, dynamic interconversion between helical and disordered conformations in Hero9 may provide sufficient client attraction for condensate partitioning while preserving the electrostatic repulsion required to maintain condensate fluidity.

## Materials and Methods

Refer to SI Appendix for details. All Hero-derived peptides were synthesized by Fmoc solid-phase synthesis. We measured CD spectra to estimate the helical content of these peptides. We performed NMR measurements for Hero9 h35 and evaluated secondary chemical shifts. All atomistic MDs were performed using GENESIS SPDYN.^55^ Initial structures and topology files for the CGMDs of Hero9 and PolyQ were prepared using GENESIS-cg-tool.^56^ The production CGMDs were performed using GENESIS CGDYN.^55,57^ We adopted the procedure described in our previous work^15^ to characterize particle distributions and construct phase diagrams.

## Supporting Information

Detailed materials and methods and additional tables and figures that are mentioned in the main text (PDF).

## Acknowledgements

We thank the RIKEN CBS Support Unit for Bio-Material Analysis for peptide synthesis and purification, and Drs. Motomasa Tanaka, Yusuke Komi, and Takashi Nomura for their support in CD measurements. This work was supported in part by MEXT JSPS Kakenhi (grant number JP21H05282 (to T.Y. and C.T.), JP25K09590 (to C.T.), JP25H01440 (to Y. Shichino), and JP26H02372 (to S.I.)), JST-FOREST (grant number JPMJFR2412 (to A.N.)), and MEXT program for Big-data-driven bio/synthetic polymer science to create absolutely circular materials (JPMXP1122714694) (to Y. Sugita), Data-Driven Research Methods Development and Materials Innovation Led by Computational Materials Science (JPMXP1020230327) (to Y. Sugita) and JST NBDC (JPMJND2603) (to Y. Sugita). The computer resources are provided by the HPCI system research projects (Project ID: ra000003, hp230072, hp240090, and hp260054) and RIKEN Hokusai project RB230018. We used artificial intelligence (AI) tools (Grammarly, ChatGPT, and Google Gemini) to edit the text and check its grammar.

