## Supporting Information for "Metastable Helices Balance Interactions and Fluidity in Biomolecular Condensates"

AUTHOR INFORMATION

Corresponding authors

[*] E-mail: t_yoda@nagahama-i-bio.ac.jp (TY)

[*] E-mail: sugita@riken.jp (Y. Sugita)

Author contributions

[†] These authors contributed equally as co-first authors.

### Materials and Methods

#### *Peptide synthesis*

All peptides were synthesized using a Liberty Blue synthesizer (CEM, USA) by Fmoc solid-phase synthesis. Rink Amide ProTide Resin (LL) 0.19 mmol / g (CEM, USA), Rink Amide Resin 0.48 mmol / g (WATANABE CHEMICAL INDUSTRIES, LTD., Japan), and Rink Amide-PEG Resin 0.23 mmol / g (WATANABE CHEMICAL INDUSTRIES, LTD., Japan) were used as solid supports for Hero11 h37, Hero9 h35, and Hero7 N30/C30, respectively, yielding C-terminal amide peptides. N-termini were acetylated using 10 % aceticanhydride in N,N-dimethylformamide (DMF). N,N'-diisopropylcarbodiimide/Ethyl cyano(hydroxyimino)acetate (Oxyma) (2/1 molar ratio) in DMF was used as an activator. Deprotection was performed with 5% Piperazine in N-methylpyrrolidone with Oxyma in Ethanol for Hero7 N30 and 20% Piperidine in DMF for all other peptides. The peptides were cleaved from the resin with a mixture of trifluoroacetic acid (TFA)/1,2-ethanedithiol/water/triisopropylsilane (94/2.5/2.5/1, v/v/v/v) followed by purification through reversed-phase high-pressure liquid chromatography (HPLC) on an InertSustain C18 column (250 × 4.6/20 mm) (GL Science, Japan) using an acetonitrile/water gradient with 0.1% TFA. Purified peptides were identified using analytical HPLC (Figure S20) with YMC-Pack PROTEIN-RP (250 x 4.6 mm I.D.) (YMC, Japan) for Hero11 h37 and Hero9 h35, and CAPCELL PAK C8 (250 x 4.6 mm I.D.) (Osaka Soda, Japan) for Hero7 N30/C30, and matrix-assisted laser desorption/ionization time-of-flight mass spectrometry (MALDI-TOF MS) (Figure S21) on a Bruker Microflex (Bruker Daltonics K.K., USA). Peptide powder was obtained through lyophilization.

#### *CD measurements*

CD spectra were measured using a JASCO J-810 (Jasco, Japan) spectropolarimeter with a Peltier temperature controller. Peptide samples were prepared as 50 μM solutions in phosphate-buffered saline (10 mM phosphate, 2.7 mM KCl, and 137 mM NaCl; Fisher Scientific) containing 500 μM tris(2-carboxyethyl)phosphine (TCEP). All spectra were accumulated using a 1 mm path-length quartz cuvette at 25°C. For all spectra in deg, baselines from the buffer and cuvette were subtracted, and the data were normalized for amide bond concentration and path length to yield mean residue ellipticity (deg $cm^2$ $dmol^{-1}$ $res^{-1}$).

#### *NMR measurements*

All NMR measurements were performed using Bruker AVANCE NEO 900 equipped with a cryo-probe at 283 K. 0.7 mM Hero9 h35 peptide was dissolved in PBS buffer with 5% $D_2O$. The conventional $^1H,^1H$ COSY, TOCSY, NOESY (mixing time = 200 ms), and $^1H,^{13}C$ HSQC spectra were used for the chemical shift assignments of Hero9 h35. TopSpin software (Bruker Biospin) was employed for processing and analysis of all spectra. The secondary chemical shifts for each amino acid are the difference between its measured chemical shifts and its random coil chemical shifts (RCCS) [1]. To avoid the overestimation of the helix under the lower temperature condition, RCCSs were calculated according to Kjaergaard *et al*, which takes temperature into account [2].

#### *The cMD simulations of full-length Hero proteins.*

We adopted the predicted structures by AlphaFold 2 as the initial conformation of Hero proteins for the conventional MD (cMD) simulations. A copy of the protein molecule was placed in a cubic periodic boundary box and solvated with 0.15 M NaCl. The system sizes are listed in Table S1. We used GENESIS SPDYN (ver. 2.0) for simulations [3]. For simulations with the CHARMM36m force field, van der Waals (vdW) interactions were cut off at 12 Å with a switching function between 10 Å and 12 Å. For Amber ff99SBws-STQ (Amber99SBws-STQ) and Amber ff14SB+TIP4P-D (Amber14SB + TIP4P-D) force fields, vdW interactions were cut off at 10 Å without a switching function. Electrostatic interactions were calculated using the particle mesh Ewald (PME) method [4]. First, a potential-energy minimization was done for 5000 steps with positional restraints ($k$ = 10 kcal/mol/$Å^2$) on heavy atoms in the protein molecule. Next, the system was further minimized for 10000 steps without positional restraints. The temperature was raised from 0.1 K to 300 K by a 100-ps constant-volume MD, during which the heavy atoms in the protein were positionally restrained ($k$ = 2 kcal/mol/$Å^2$). Here, we used the velocity-Verlet integrator and a time step of 2.0 fs. Bonds involving hydrogen are constrained [5]. Then, a 200-ps NPT simulation was performed with positional restraints, followed by a 200-ps unrestrained NPT simulation. Temperature and pressure were controlled by the Bussi thermostat/barostat [6,7]. The coupling times for the temperature ($\tau_T$) and pressure ($\tau_P$) controls were both set to 5.0 ps. Subsequently, we performed a 1-μs NVT simulation using the RESPA integrator, with long-range interactions calculated every two steps. Hydrogen mass repartitioning (HMR) was applied, enabling an integration time step of 3.5 fs [8]. The hydrogen mass was scaled by a factor = 3.0. The first 1.05 ns of the 300-K NVT MD trajectory was not included in the subsequent analyses.

*All-atom gREST MD simulations of Hero-derived peptides.*

The gREST simulations of Hero-derived peptides were also performed using ver. 2.0 or 2.1 (for Hero9 h35 systems) of GENESIS SPDYN [3]. The initial conformation of the peptide was disordered, with no α-helical structure. The peptide was placed in a cubic box with periodic boundary conditions and solvated with 0.15 M NaCl. System dimensions are listed in Table S1. First, we performed a potential-energy minimization for 5000 steps with positional restraints on heavy atoms in the peptide molecule ($k = 10$ kcal/mol/$Å^2$). Next, we performed a constant-volume MD for 100 ps, increasing the temperature linearly from 0.1 K to 300 K, and an NPT MD for 200 ps at 300 K and 1.0 atm, both with the positional restraints. We used the velocity Verlet integrator, and the time step was 2.0 fs. Bonds involving hydrogen are constrained [5]. Temperature and pressure (in NPT MD) were controlled by the Bussi thermostat ($\tau_T = 5$ ps) and barostat ($\tau_P = 5$ ps) [6,7]. After that, 1-ns NVT MD was performed without positional restraints. In this NVT MD, we used HMR, and the time step was 4.0 fs.

After preparing the temperature list using the temperature generator for REMD simulations (https://virtualchemistry.org/remd-temperature-generator/), we performed 1.05 ns NVT equilibration with 12 (or 14) replicas without exchange. In this and the subsequent MDs, we used the RESPA integrator with a time step of 3.5 fs. Long-range interactions were calculated every two steps. HMR was used with the hydrogen mass scaling factor of 2.5 (with Amber99SBws-STQ or Amber14SB force fields) or 3.0 (with Charmm 36m force field) [8]. We regarded LJ, dihedral-angle, and CMAP (only with CHARMM36m force field) interactions within the peptide molecule as the “solute” interactions. In the simulations of Hero9 h35, electrostatic interactions within the peptide molecule and the minimum number of neutralizing ions were also considered solute interactions. Then, we carried out a gREST MD, during which an exchange was attempted every 300 steps. The subsequent analyses did not include the first 21 ns of the gREST MD trajectory. The lowest solute temperature was 300.0 K. The highest solute temperature was 501.9 K for Hero9 h35 systems. For the other systems, it ranged from 594.0 K to 605.8 K. In the gREST MD of Hero11 h37 with CHARMM36m, the solute-temperature table was updated once to make the replica-exchange acceptance ratio uniform. The lengths of the production gREST MDs are listed in Table S2. The trajectory at the lowest solute temperature (= 300 K) was used for analyses. The standard errors shown in figures were calculated using the block averages.

##### *All-atom gREST MD simulations of the two-chain systems (Hero9 h13 and Q13)*

The gREST MDs for the two-chain systems containing Hero9 h13 and Q13 were also performed using GENESIS SPDYN (ver. 2.1) [3]. We performed two gREST simulations: one with dihedral-angle restraints to maintain the α-helix in Hero9 h13, and the other without.

Hero9 h13 and the fully extended Q13 were placed in a cubic box and solvated with 0.15 M NaCl. The initial structure of Hero9 h13 was fully helical in the simulation with the dihedral-angle restraints and fully extended in the simulation without them. We used the Amber99SBws-STQ force field. The system sizes are listed in Table S1. The simulation procedure was the same as gREST of single-chain systems except for several differences described below. The target dihedral angle values for the dihedral-angle restraints were $\varphi = -57°$ and $\psi = -47°$, and the force constant was 3.9 $\text{kcal/mol/rad}^2$ until the 200-ps NPT equilibration and 0.8 $\text{kcal/mol/rad}^2$ thereafter. The flat-bottom distance restraint was applied to the distances between the centers of mass (COM) of the two chains. The target distance within which the restraint energy is zero and the force constant were 35 Å and 0.005 $\text{kcal/mol/Å}^2$, respectively. The number of replicas was 10. The lowest solute temperature for gREST was 300.0 K.

The highest solute temperatures were 592.0 K and 593.5 K for the system with and without dihedral-angle restraints, respectively. We regarded LJ, dihedral-angle, and electrostatic interactions within the peptide molecules, and the minimum number of ions needed to neutralize the system’s net charge, as the “solute” interactions. The first 31.5 ns of the gREST MD trajectory was excluded from subsequent analyses. The exchange acceptance probability is listed in Table S2. The time courses of solute temperature IDs are shown in Figure S16, showing that good random walks were achieved.

##### *Coarse-grained MD of the Hero9 and polyQ system*

We performed residue-level coarse-grained (CG) MD simulations of full-length Hero9 together with a 100-residue polyQ chain as its client. Hero9 was modeled either using the AlphaFold-predicted structure (Hero9-AF) or as a fully disordered chain (Hero9-IDP). PolyQ was modeled as a fully intrinsically disordered chain. For the folded α-helical regions of Hero9, the AICG2+ model [9] was employed to maintain the secondary structure, while all disordered regions were described using the HPS model for both local and non-local interactions. Interactions between the folded domains and the disordered regions were also described by the HPS potential [10]. The HPS-Urry parameter set was used for the HPS potentials [11]. Electrostatic interactions were modeled with the Debye-Hückel approximation, assuming a monovalent salt concentration of 150 mM. Cutoffs of 20 Å and 35 Å were applied for the HPS and electrostatic interactions, respectively.

All CG simulations were performed using the MD package GENESIS [3,12]. Initial structures and topology files were prepared using GENESIS-cg-tool [13]. We first simulated single-chain systems of polyQ, Hero9-AF, and Hero9-IDP. Monotypic systems were then constructed by duplicating the single-chain structures to generate systems containing 500 polyQ, 500 Hero9-AF, or 500 Hero9-IDP chains, respectively. Similarly, mixture systems were prepared containing 500 polyQ chains together with 500 Hero9-AF or 500 Hero9-IDP chains.

For all multiple-chain systems, we first performed “box-shrinking” simulations to gradually compress the simulation box to a size of $150 \times 150 \times 3000 \text{ Å}^3$ over $10^6$ steps using GENESIS ATDYN. The resulting structures were then simulated in the NVT ensemble using Langevin dynamics with a friction coefficient of $0.01\ \mathrm{ps}^{-1}$. Production runs were performed with GENESIS CGDYN [12]. All systems were simulated at 250 K, 260 K, 270 K, and 280 K. Monotypic systems were run for $2 \times 10^7$ steps, while mixture systems were run for $2 \times 10^8$ steps. For mixture systems, the first $1 \times 10^8$ steps were considered to be equilibration and excluded from the analysis.

We adopted the procedure described in our previous work [14] to characterize particle distributions and construct phase diagrams. Specifically, the simulation box was divided into bins, and the local density at each position was calculated. Regions with density above a defined threshold were classified as the dense phase, while the remainder was assigned to the dilute phase. At several lower temperatures (250 K to 280 K for the monotypic polyQ system, and 250 K and 260 K for the mixture systems), where both dense and dilute phases were clearly distinguishable, we fitted the densities of the two phases to estimate the critical point.

### Supporting Tables

#### Table S1. Simulation system sizes.

| solute | force field | box size (Å) | N |
|---|---|---|---|
| Hero7 | Amber99SBws-STQ | 161 | 550210 |
| Hero9 | Amber99SBws-STQ | 181 | 780037 |
| Hero11 | Amber99SBws-STQ | 181 | 779828 |
| Hero7 | Charmm 36m | 161 | 404876 |
| Hero9 | Charmm 36m | 180 | 567379 |
| Hero11 | Charmm 36m | 180 | 566884 |
| Hero7 N30 | Amber99SBws-STQ | 120 | 227739 |
| Hero7 C30 | Amber99SBws-STQ | 120 | 227759 |
| Hero9 h35 | Amber99SBws-STQ | 123 | 246571 |
| Hero9 h60 | Amber99SBws-STQ | 120 | 227639 |
| Hero11 h37 | Amber99SBws-STQ | 110 | 174799 |
| Hero7 N30 | Charmm 36m | 120 | 166738 |
| Hero7 C30 | Charmm 36m | 120 | 166833 |
| Hero9 h35 | Charmm 36m | 123 | 179739 |
| Hero11 h37 | Charmm 36m | 110 | 127802 |
| Hero9 h35 | Amber14SB+TIP4P-D | 123 | 240983 |
| Hero11 h37 | Amber14SB+TIP4P-D | 110 | 173551 |
| h13+PQ13* | Amber99SBws-STQ | 90 | 96238 |
| h13+PQ13** | Amber99SBws-STQ | 90 | 96218 |

N is the number of particles (including dummy atoms in water) in the simulated system.

* The two-chain system that contains Hero9 h13 and Q13 with the dihedral-angle restraints to maintain the α-helix of Hero9 h13.

** The two-chain system that contains Hero9 h13 and Q13 without dihedral-angle restraints.

#### Table S2. Replica-exchange acceptance probability.

| **System** | Hero7 N30 | Hero7 N30 | Hero7 C30 | Hero7 C30 | Hero9 h35 | Hero9 h35 | Hero9 h35 | Hero9 h60 | Hero11 h37 | Hero11 h37 | Hero11 h37 | h13+PQ13 * | h13+PQ13 ** |
|---|---|---|---|---|---|---|---|---|---|---|---|---|---|
| **force field** | ff99SBws-STQ | c36m | ff99SBws-STQ | c36m | ff99SBws-STQ | c36m | ff14SB+TIP4PD | ff99SBws-STQ | ff99SBws-STQ | c36m | ff14SB+TIP4PD | ff99SBws-STQ | ff99SBws-STQ |
| **L** | 630 ns | 630 ns | 630 ns | 630 ns | 630 ns | 1197 ns | 630 ns | 630 ns | 525 ns | 840 ns | 525 ns | 840 ns | 1585.5 ns |
| **Nex** | 310000 | 310000 | 310000 | 310000 | 310000 | 580000 | 310000 | 310000 | 260000 | 410000 | 260000 | 415000 | 770000 |
| **P1** | 0.32 | **0.33** | 0.36 | 0.36 | 0.43 | 0.44 | 0.43 | **0.25** | **0.29** | 0.35 | 0.35 | **0.33** | 0.34 |
| **P2** | **0.31** | 0.35 | 0.36 | 0.38 | 0.41 | 0.44 | 0.43 | 0.27 | 0.31 | 0.33 | 0.36 | 0.34 | 0.34 |
| **P3** | 0.34 | 0.36 | 0.36 | 0.38 | **0.41** | 0.44 | **0.42** | 0.27 | 0.32 | **0.31** | 0.37 | 0.34 | 0.34 |
| **P4** | 0.35 | 0.36 | 0.36 | 0.38 | 0.41 | **0.44** | 0.42 | 0.26 | 0.33 | 0.34 | 0.36 | 0.34 | 0.34 |
| **P5** | 0.35 | 0.37 | 0.37 | 0.38 | 0.41 | 0.44 | 0.43 | 0.26 | 0.33 | 0.32 | 0.36 | 0.34 | 0.34 |
| **P6** | 0.35 | 0.36 | 0.37 | 0.38 | 0.42 | 0.44 | 0.43 | 0.27 | 0.34 | 0.35 | 0.36 | 0.34 | 0.34 |
| **P7** | 0.35 | 0.36 | 0.37 | 0.38 | 0.42 | 0.44 | 0.43 | 0.27 | 0.33 | 0.33 | 0.35 | 0.34 | 0.34 |
| **P8** | 0.35 | 0.36 | 0.36 | 0.38 | 0.42 | 0.45 | 0.43 | 0.27 | 0.34 | 0.34 | 0.35 | 0.34 | 0.33 |
| **P9** | 0.35 | 0.36 | 0.36 | 0.37 | 0.42 | 0.45 | 0.43 | 0.27 | 0.33 | 0.33 | **0.35** | 0.34 | **0.32** |
| **P10** | 0.35 | 0.36 | 0.36 | 0.37 | 0.43 | 0.46 | 0.43 | 0.27 | 0.33 | 0.34 | 0.35 | - | - |
| **P11** | 0.35 | 0.35 | **0.36** | **0.36** | 0.43 | 0.46 | 0.44 | 0.27 | 0.33 | 0.34 | 0.36 | - | - |
| **P12** | - | - | - | - | - | - | - | 0.28 | - | - | - | - | - |
| **P13** | - | - | - | - | - | - | - | 0.28 | - | - | - | - | - |

L is the simulation length per replica of the production gREST MD. $N_{ex}$ is the number of exchange trials in the gREST MD. P*i* is the replica-exchange acceptance probability between replicas with the *i*-th and the $i+1$-th solute temperatures. The smallest value in each gREST MD is shown in boldface.

* The two-chain system that contains Hero9 h13 and Q13 with the dihedral-angle restraints to maintain the helical structure of Hero9 h13.

** The two-chain system that contains Hero9 h13 and Q13 without dihedral-angle restraints.

**Table S3. Average values of the radius of gyration (Å) of Hero-derived peptides.**

| force field | Hero7 N30 | Hero7 C30 | Hero9 h35 | Hero9 h60 | Hero11 h37 |
| --- | --- | --- | --- | --- | --- |
| Amber99SBws-STQ | 14.4 (±0.2) | 14.6 (±0.1) | 12.5 (±0.3) | 19.3 (±0.3) | 17.4 (±0.1) |
| Charmm 36m | 15.2 (±0.2) | 15.2 (±0.4) | 12.0 (±0.1) | - | 13.6 (±0.4) |
| Amber14SB+TIP4P-D | - | - | 12.8 (±0.3) | - | 17.8 (±1.3) |

The radius of gyration was derived from the 300-K trajectories of gREST MDs. Values in parentheses represent standard errors.

### Supporting Figures

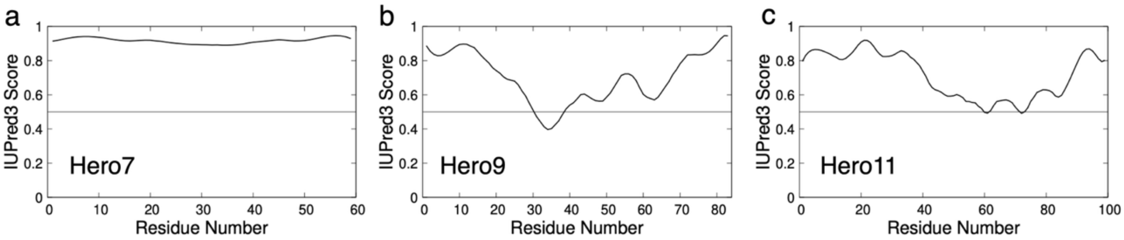


**Figure S1. Disorder profiles of (a) Hero7, (b) Hero9, and (c) Hero11 predicted by IUPred3.**

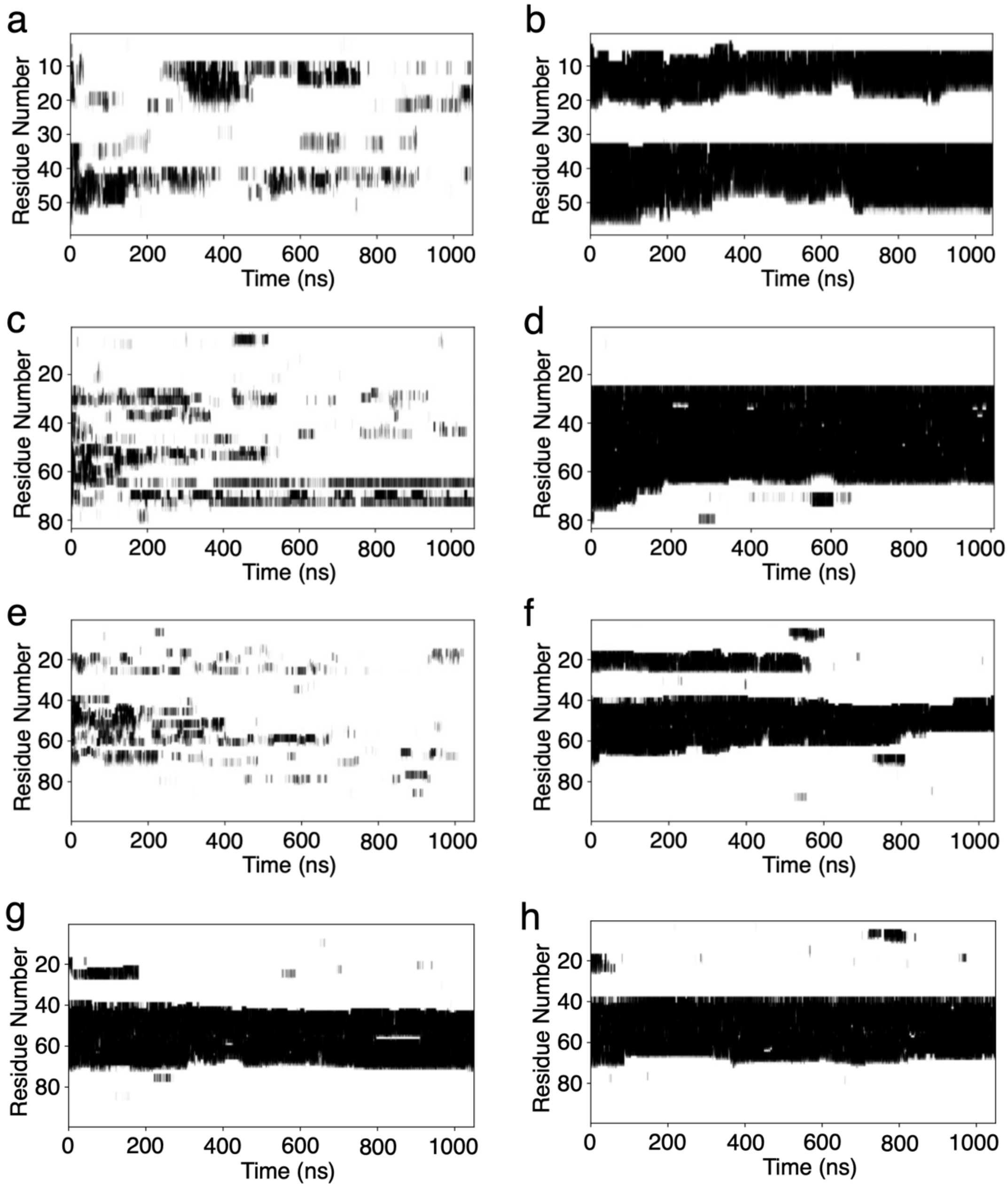



**Figure S2. Time evolution of α-helical structure for each residue during the cMD simulations of full-length Hero proteins at 300 K.** Simulations of Hero7 (a, b), Hero9 (c, d), and Hero11 (e-h) were started from the AlphaFold-2 structure. Helix was assigned using DSSP [15]. The force field was Amber99SBws-STQ in (a, c, e) and CHARMM36m in the other panels.

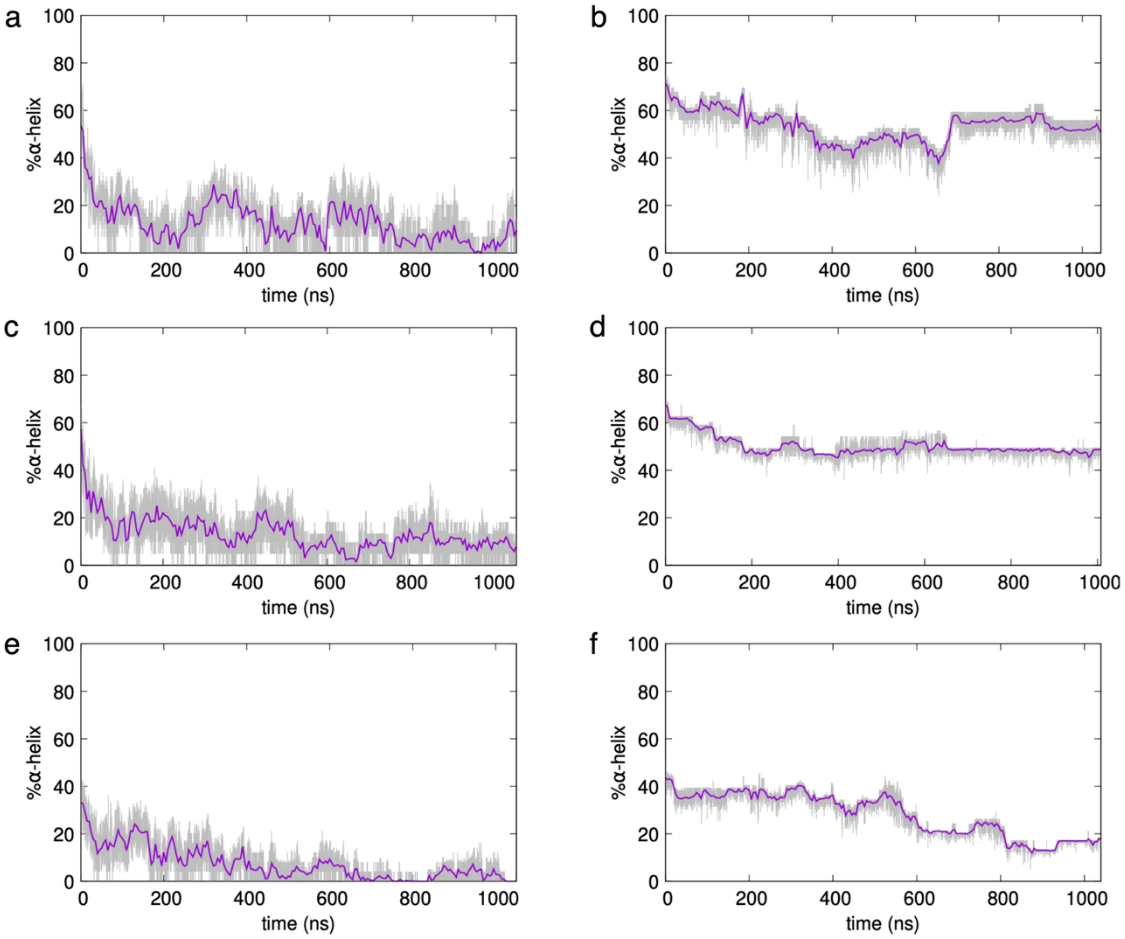


**Figure S3. Time courses of α-helical contents from cMD simulations of full-length Hero proteins at 300 K**. Simulations of Hero7 (a,b), Hero9 (c,d), and Hero11 (e,f) were started from the conformations predicted by AlphaFold 2. Purple lines show the raw data (gray lines) smoothed using 5-ns time windows. Helical content was determined using DSSP [15]. The force fields was Amber99SBws-STQ in (a, c, e) and CHARMM36m in (b, d, f).

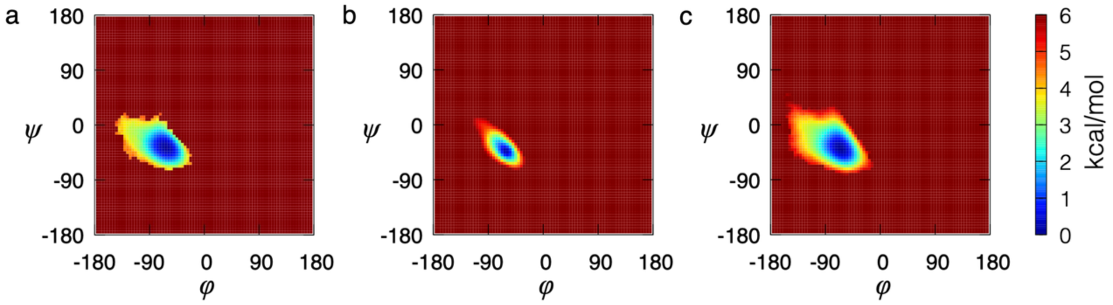


**Figure S4. Backbone dihedral-angle distribution map of α-helix-forming residues evaluated from the 300-K cMD simulations of Hero9 using (a) Amber99SBws-STQ, (b) CHARMM36m, and (c) Amber99SBws-STQ without NBFIX.** Helical residues were identified using DSSP [15]. Three residues at each end of α-helices, as well as terminal residues, proline, and glycine, were excluded from the analysis. The color scale indicates free energy in kcal/mol.

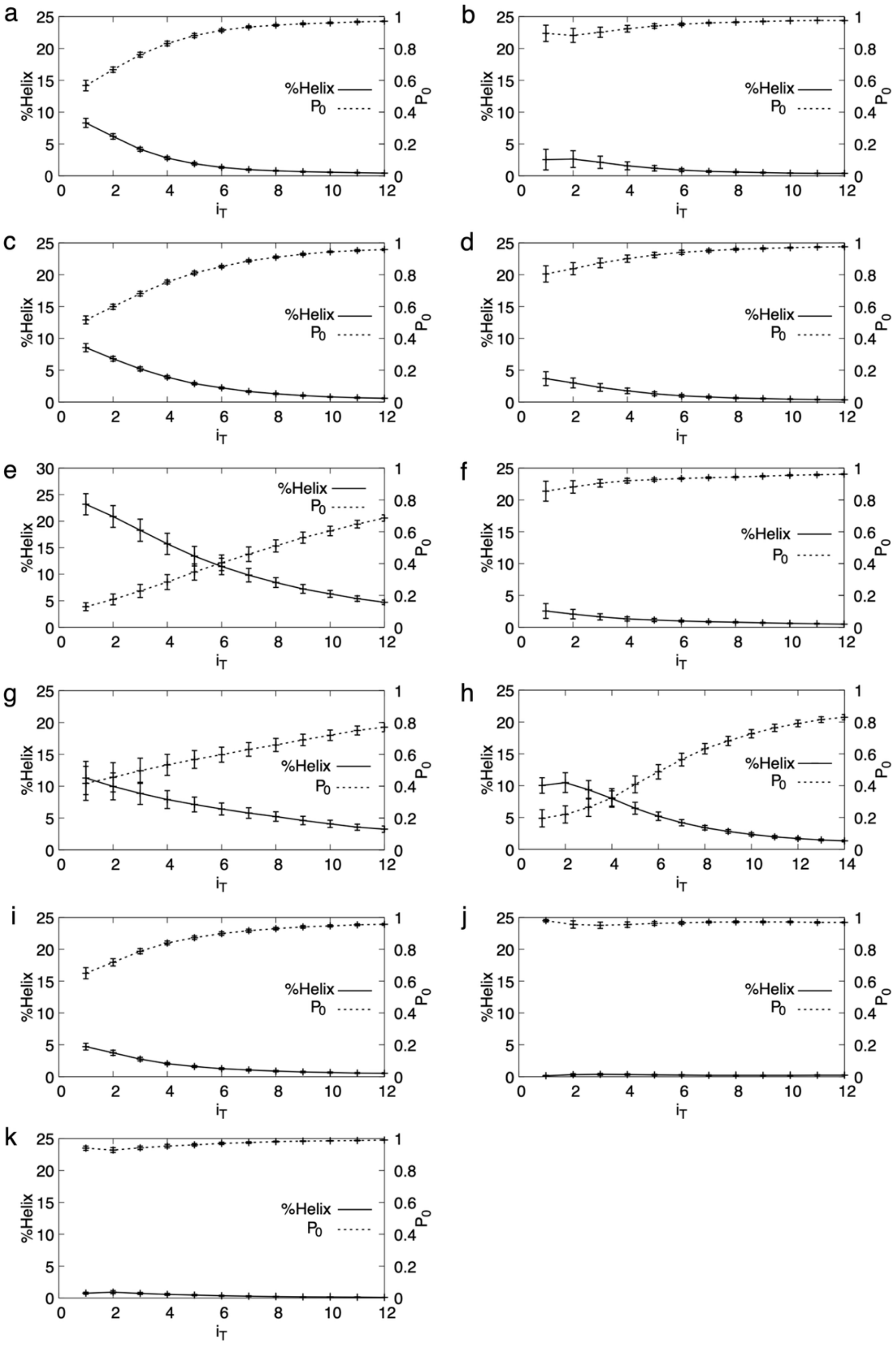


**Figure S5. The α-helical content (%Helix, solid line, left axis) and the probability of conformations lacking α-helices ($P_0$, dotted line, right axis) as functions of the solute-temperature index ($i_T$) in gREST simulations of Hero-derived peptides.** The smallest $i_T$ (= 1) corresponds to the lowest solute temperature (= 300 K). Error bars represent standard errors. (a,b) Hero7 N30, (c,d) Hero7 C30, (e,f,g) Hero9 h35, (h) Hero9 h60, and (i,j,k) Hero11 h37 peptides. The force field used in gREST was Amber99SBws-STQ in (a, c, e, h, i), CHARMM36m in (b, d, f, j), and Amber14SB + TIP4P-D in (g, k).

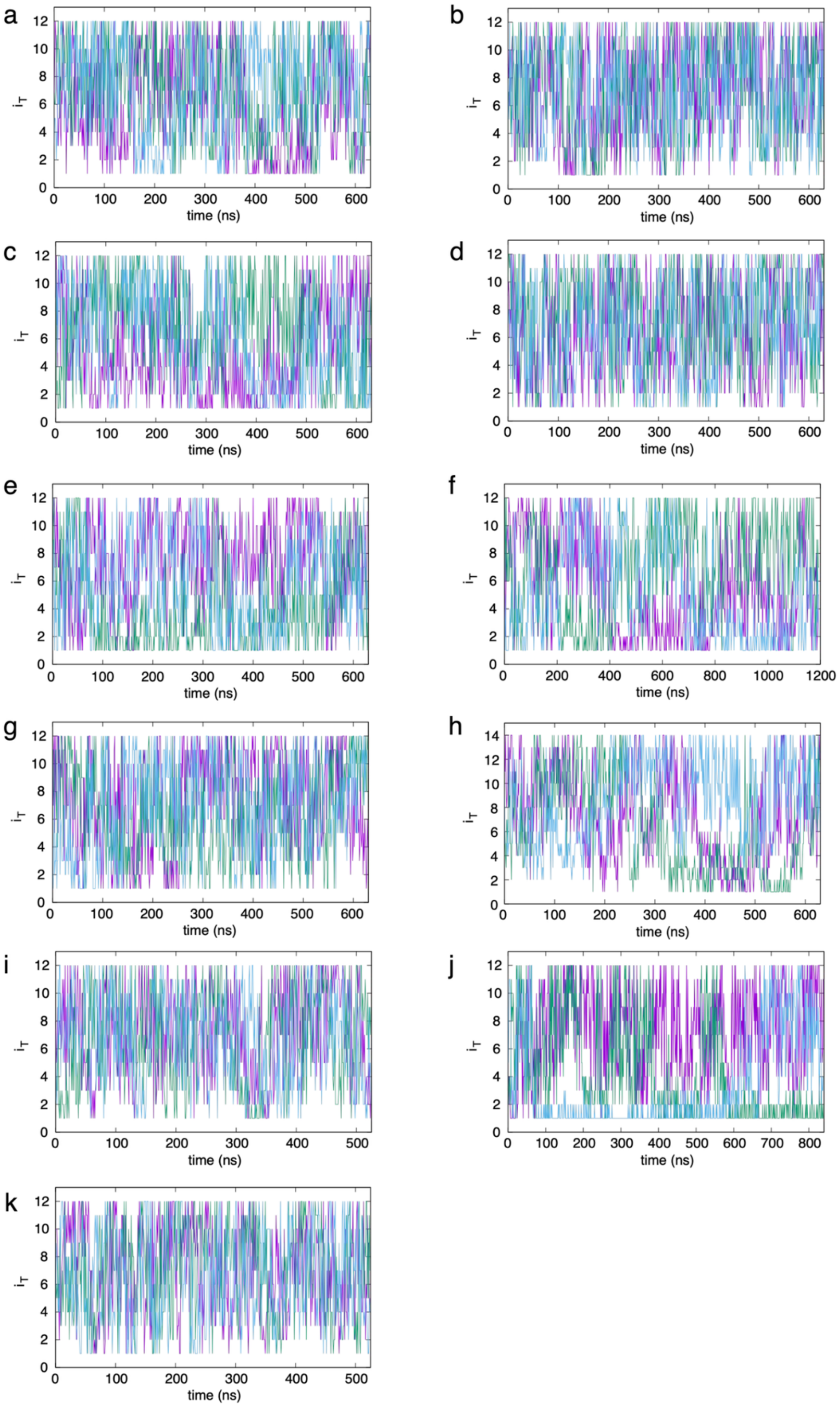



**Figure S6. Time courses of the solute-temperature index for the 4th, 8th, and 12th replicas from gREST MDs of Hero-derived peptides.** (a,b) Hero7 N30, (c,d) Hero7 C30, (e,f,g) Hero9 h35, (h) Hero9 h60, and (i,j,k) Hero11 h37 peptides. The force field used in gREST was Amber99SBws-STQ in (a, c, e, h, i), CHARMM36m in (b, d, f, j), and Amber14SB + TIP4P-D in (g, k).

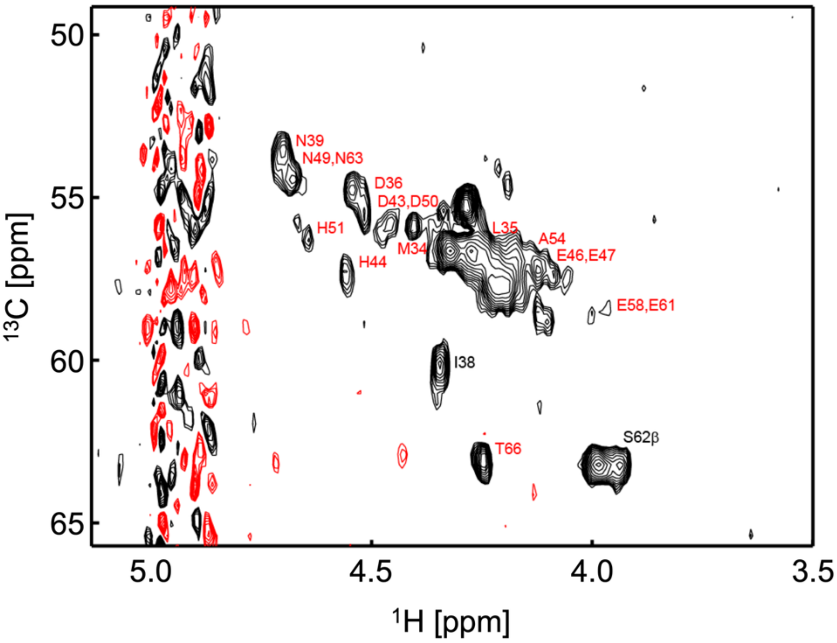


**Figure S7. $^{1}H$,$^{13}C$-HSQC spectrum of the Cα-Hα region of Hero9 h35**. Assigned signals are labeled with amino acid type and residue number. Labels for residues with helical propensity, as estimated from secondary chemical shift analysis, are colored in red, whereas all other labels are colored in black.

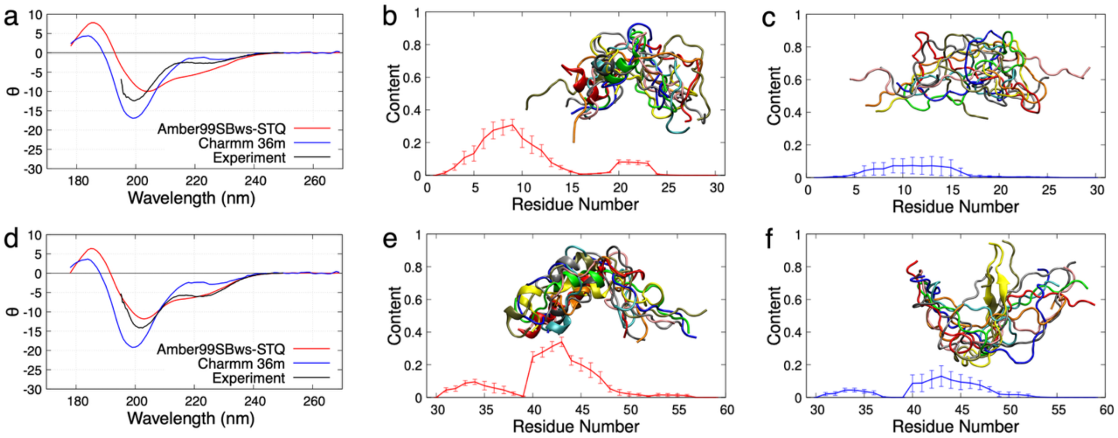


**Figure S8. The α-helix formation in Hero7-derived peptides evaluated by gREST MDs.** (a, d) Predicted CD spectra of Hero7 N30 (a) and C30 (d). Experimental CD spectra are also shown for comparison. The unit of mean residue ellipticity (θ) is $10^3$ degree $cm^2$ $dmol^{-1}$. Predicted spectra were obtained by SESCA using the DS5-4SC1 basis set. (b, c, e, f) The α-helical content of Hero7 N30 (b,c) and C30 (e,f) as a function of the residue index at 300 K evaluated from gREST MDs. Residues are numbered according to their positions in the full-length Hero7. The force fields used in gREST are Amber99SBws-STQ in (b) and (e) and CHARMM36m in (c) and (f). Error bars represent standard errors. Ten randomly selected conformations from the gREST 300-K trajectory are shown in the inset.

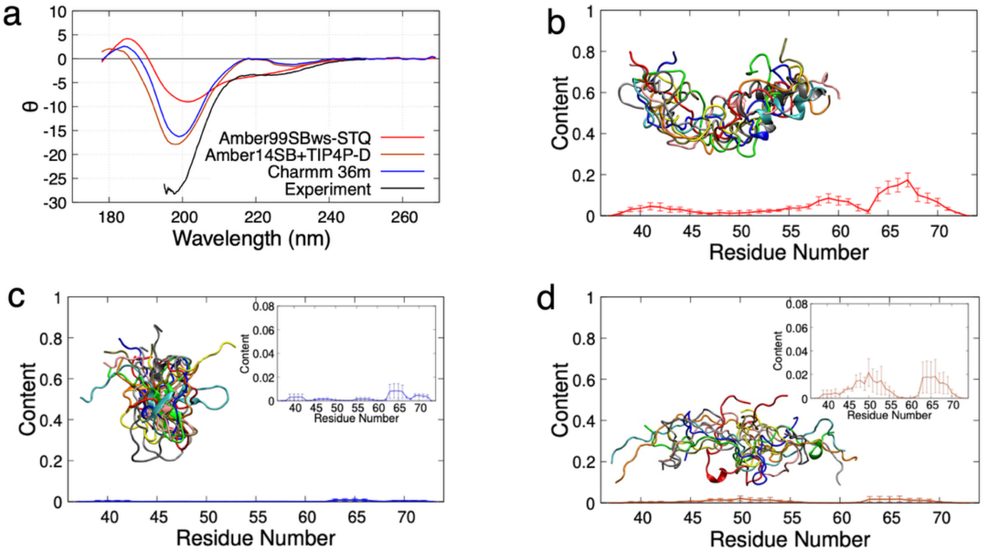


**Figure S9. α-helix formation in Hero11 h37 characterized by gREST simulations.** (a) Predicted and experimental CD spectrum. The unit of mean residue ellipticity (θ) is $10^3$ degree $cm^2$ $dmol^{-1}$. Predicted spectra were calculated by SESCA using the DS5-4SC1 basis set. (b-d) α-helical contents of Hero11 h37 as a function of residue index at 300 K from gREST MDs. Force fields are Amber99SBws-STQ in (b), CHARMM36m in (c), and Amber14SB + TIP4P-D in (d). Error bars represent standard errors. Ten randomly selected conformations from the 300-K gREST trajectory are shown in the inset. Residues are numbered according to their positions in the full-length Hero11 in (b-d).

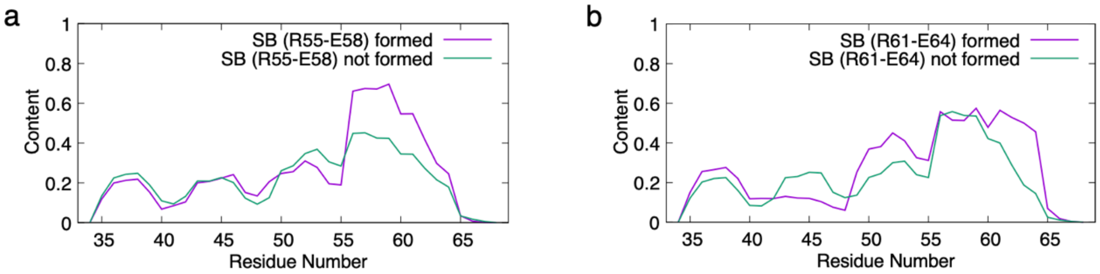


**Figure S10. Effect of salt bridging on helix formation.** Vertical axis represents the α-helical content averaged over conformers with (magenta) and without (green) the specified salt bridge formed. These were evaluated from the gREST 300-K trajectory of Hero9 h35 with Amberr99SBws-STQ. Residues are numbered according to their positions in the full-length Hero9.

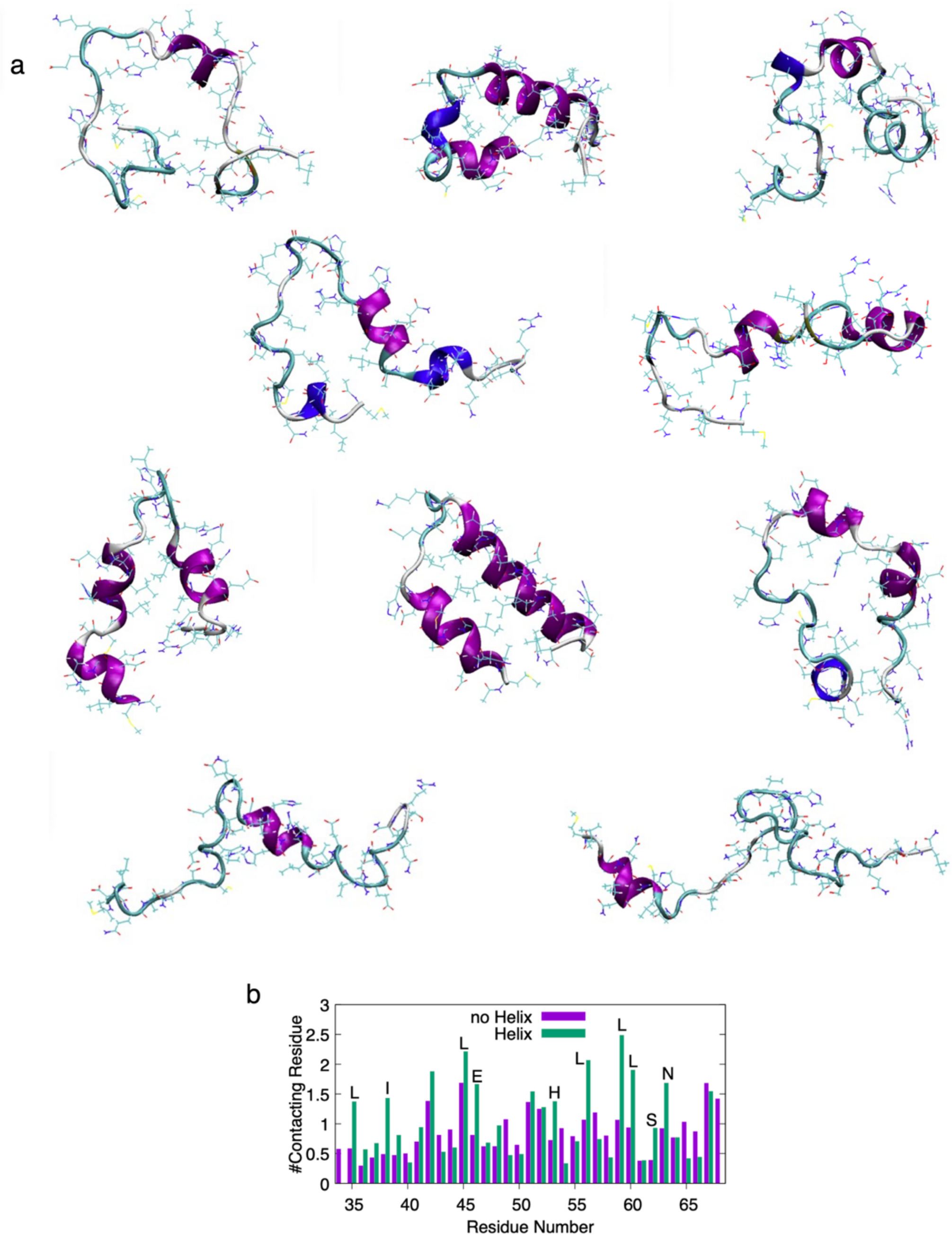


**Figure S11 Conformations and nonlocal inter-residue contacts of Hero9 h35 from gREST simulations.** (a) Conformations of Hero9 h35 randomly selected from the 300-K gREST trajectory with Amber99SBws-STQ force field. The same conformers are also shown in Figure 2a after superposition. α-helices and $3_{10}$ helices are colored in magenta and blue, respectively. (b) The number of nonlocal inter-residue contacts within Hero9 h35. The average number of contacts per residue with (green) and without (magenta) helix formation was evaluated from the gREST 300-K trajectory with Amber99SBws-STQ. A contact was defined by a heavy-atom distance cutoff of 4.5 Å between residues with sequence separation $|i - j| > 4$. One-letter codes for amino acids are shown for some residues, for which the number of contacts increased by helix formation. Residues are numbered according to their positions in the full-length Hero9.

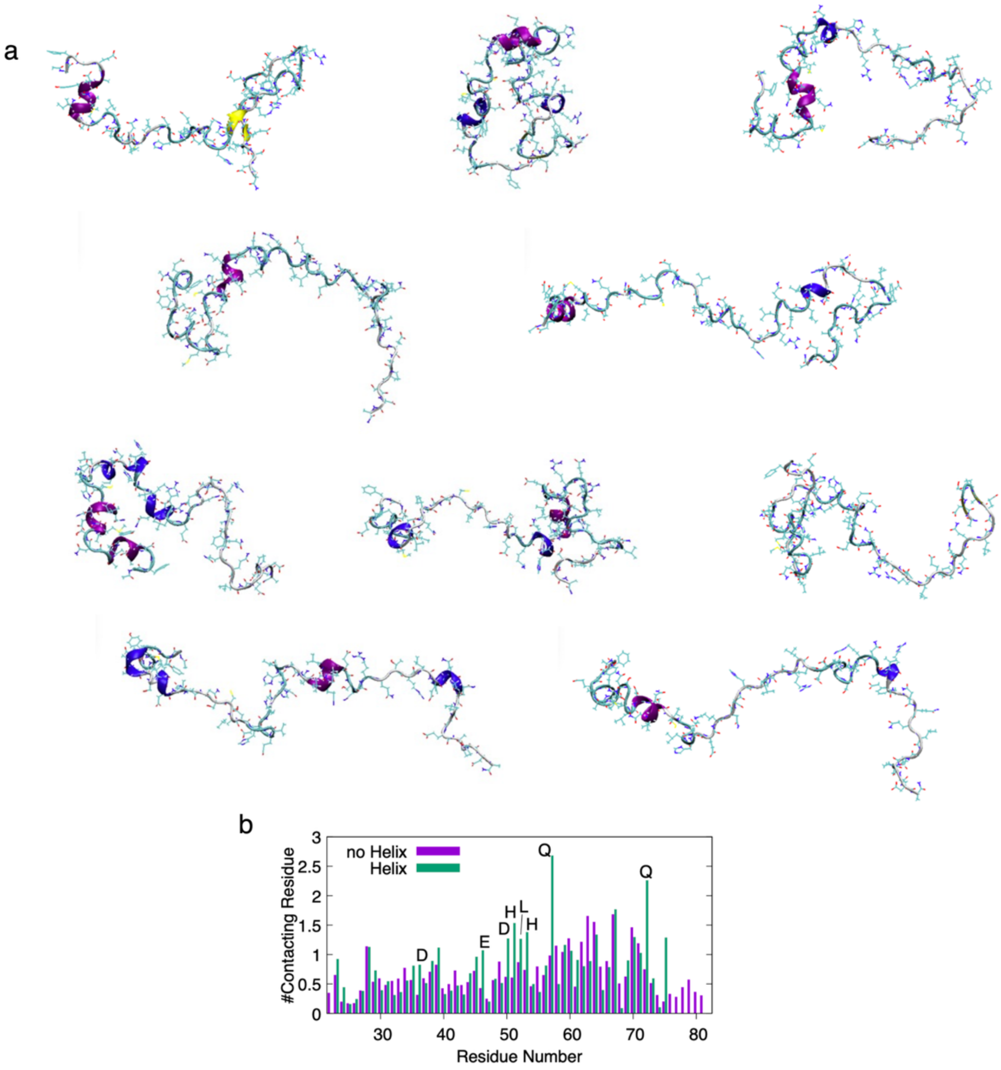


**Figure S12. Conformations and nonlocal inter-residue contacts of Hero9 h60 from gREST simulations.** (a) Conformations of Hero9 h60 randomly taken from the 300-K trajectory of gREST MD with the Amber99SBws-STQ force field. The same conformers are also shown in Figure 2f after superposition. The α-helices, $3_{10}$ helices, and β-sheets are colored in magenta, blue, and yellow, respectively. (b) The number of non-local inter-residue contacts within Hero9 h60. The average number of contacts per residue with (green) and without (magenta) helix formation was evaluated from the gREST 300-K trajectory with Amber99SBws-STQ. A contact was defined by a heavy-atom distance cutoff of 4.5 Å between residues with sequence separation $|i - j| > 4$. One-letter codes for amino acids are shown for some residues, for which the number of contacts increased by helix formation. Residues are numbered according to their positions in the full-length Hero9.

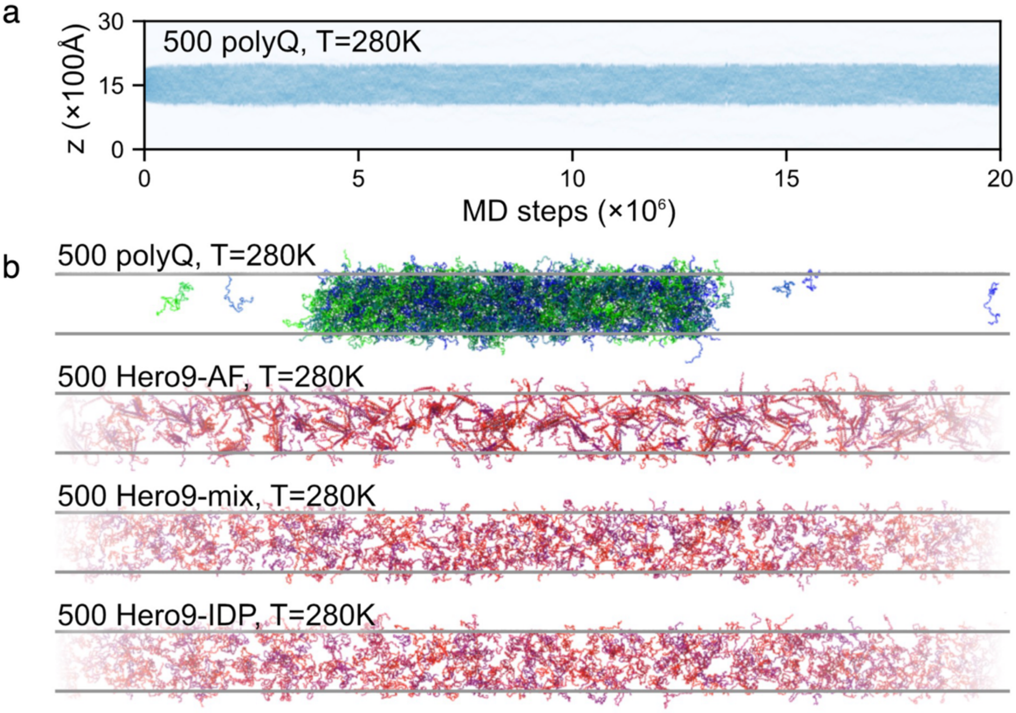



**Figure S13. Phase separation of monotypic polyQ and Hero9 systems in CG simulations.** (a) Time evolution of the polyQ density profile along the z-axis (the longest box dimension). (b) Representative snapshots of the monotypic polyQ, Hero9-AF, Hero9-mix, and Hero9-IDP systems at 280 K.

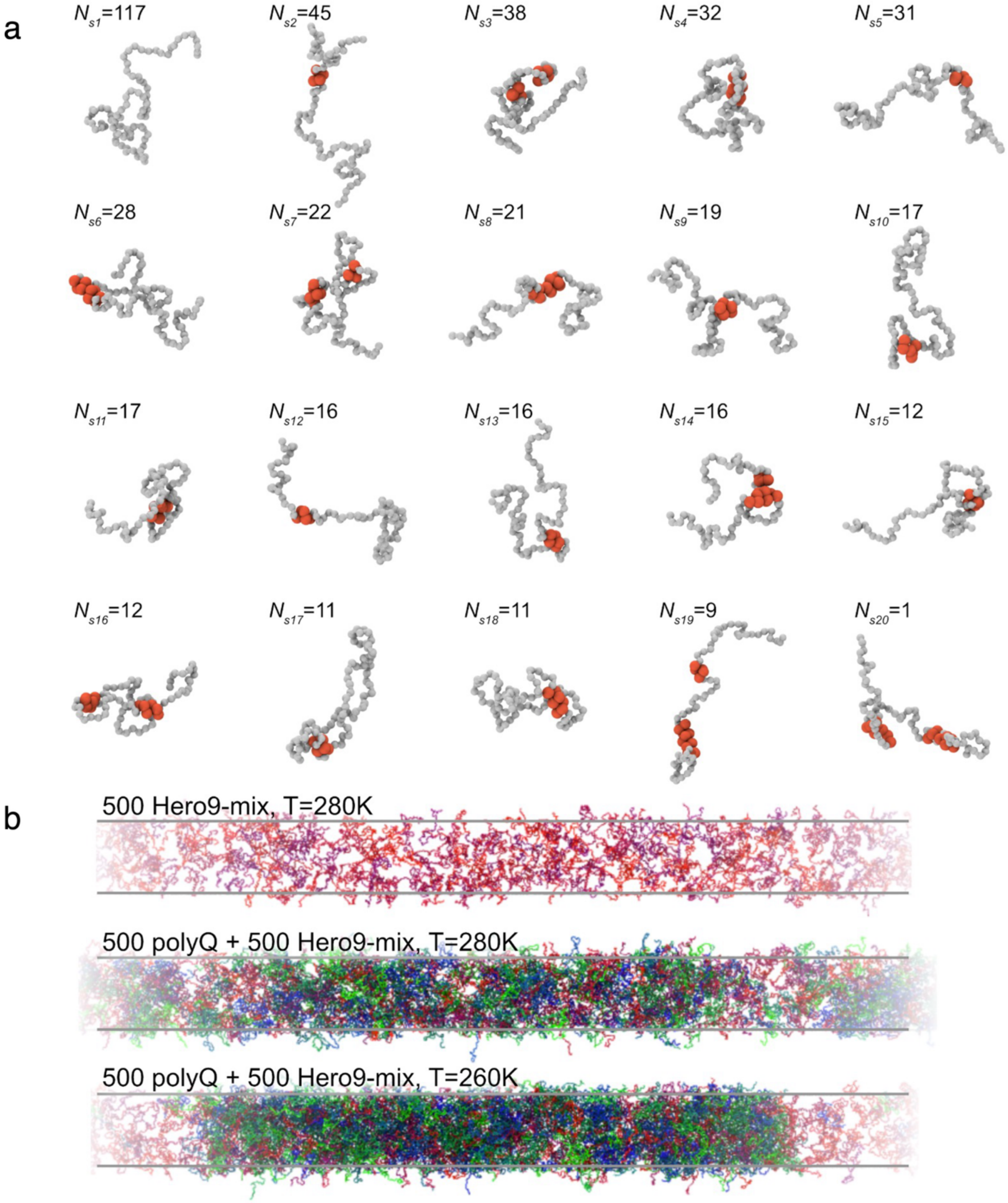


**Figure S14. Composition and snapshots of the Hero9-mix systems.** (a) Setup and composition of the Hero9-mix systems. We prepared a system containing 500 Hero9 chains. These chains were assigned different conformational restraints based on the results from all-atom (AA) gREST simulation of Hero9 h60. Specifically, we identified the representative 20 helix-formation patterns (denoted as $s_1$ to $s_{20}$) observed in the AA simulation by k-means clustering. For each chain type, if an α-helix (represented as red spheres) was present, we employed AICG2+ potentials to maintain the secondary structure. The number of chains belonging to each chain type ($N_{s_i}$) was determined by the probability of observing that type ($p(s_i)$) in the AA simulation, according to the formula: $N_{s_i} = 500 \cdot p(s_i)$. (b) Snapshots of the monotypic Hero9-mix system (top) and polyQ/Hero9-mix system at 280 K (middle) and 260 K (bottom).

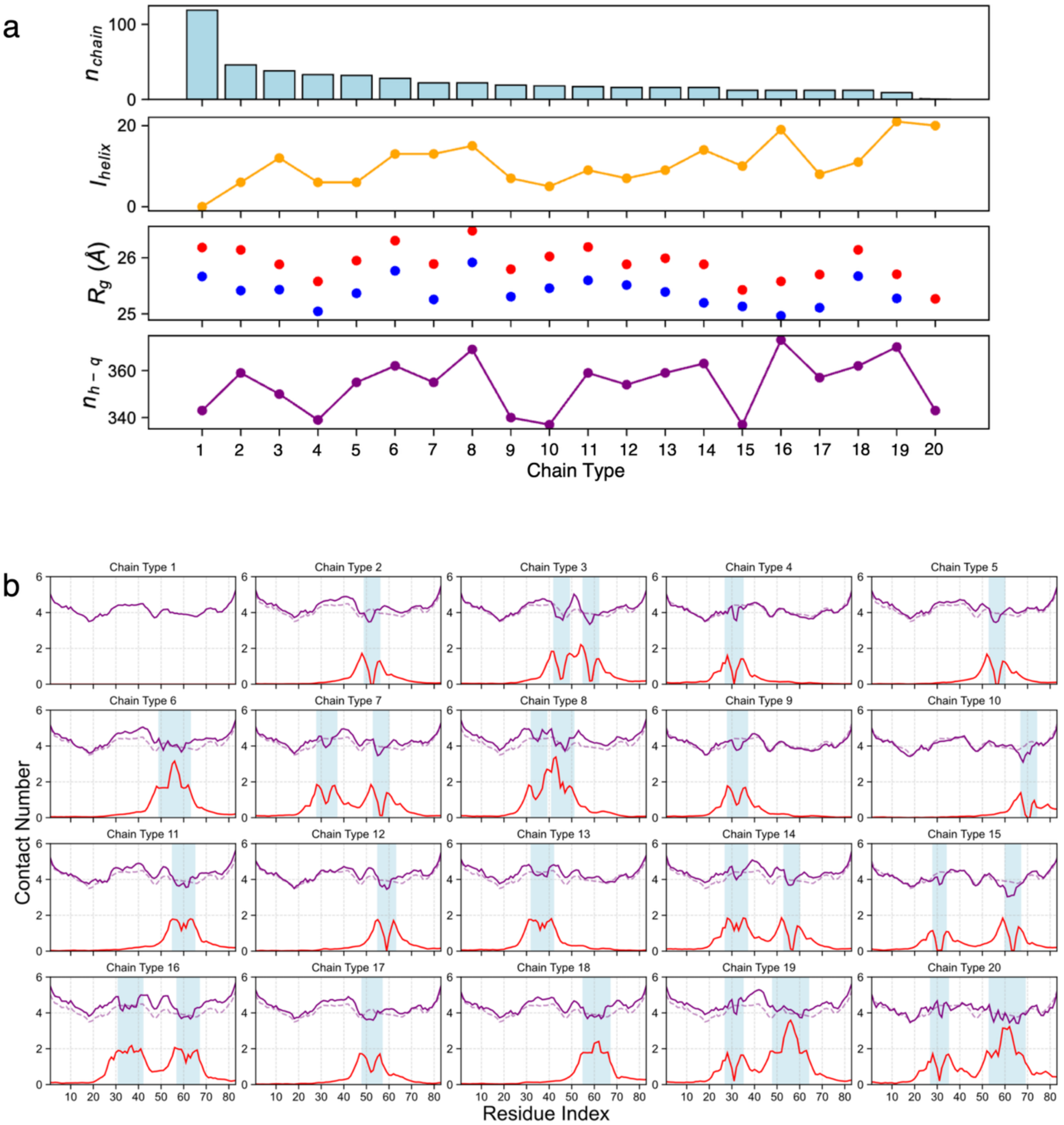


**Figure S15. Conformations and contact analysis results for each chain type of Hero9 in the polyQ + Hero9-mix system.** (a) The number of chains ($n_{\text{chain}}$), the number of helical residues ($l_{\text{helix}}$), radius of gyration ($R_g$), and the number of Hero9-polyQ inter-residue contacts ($n_{\text{h-q}}$) are plotted for each chain type. The $R_g$ value plotted here is the average for chains inside (red) and outside (blue) the condensate. (b) The number of inter-residue contacts per residue within the condensate. Hero9-polyQ residue-residue contacts were counted for each chain type (purple solid line). The values for type 1 (*i.e.*, fully disordered Hero9) are also shown for comparison (purple dashed line). The helical residues in each type are shaded in light blue. The number of intra-chain contacts with helical residues is also plotted (red line). We excluded residue pairs with $|i - j| \leq 4$ from this analysis, where $i$ and $j$ are residue indices of the contacting residues.

(continued)

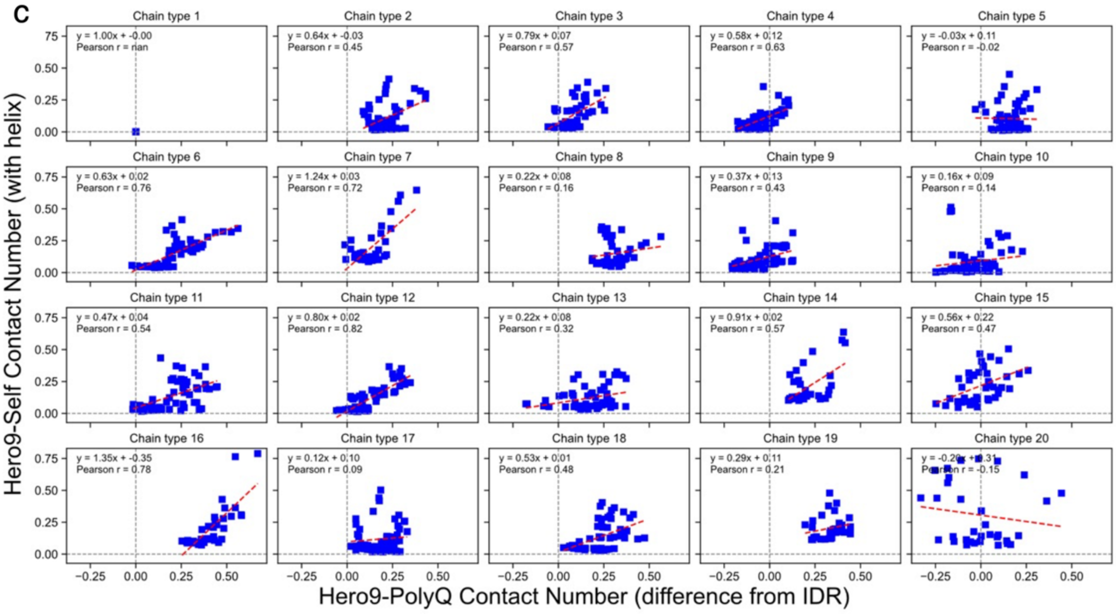


(c) Relation between average number of Gln residues in polyQ contacting with each residue in Hero9 (horizontal axis) and the number of intra-chain contacts by the residue with helical residues (vertical axis). Only disordered residues distant by at least 6 residues from helices of Hero9 within the condensate are considered. The contact numbers are plotted for each chain type of Hero9-mix. The regression line and Pearson’s correlation coefficient are also shown with each plot.

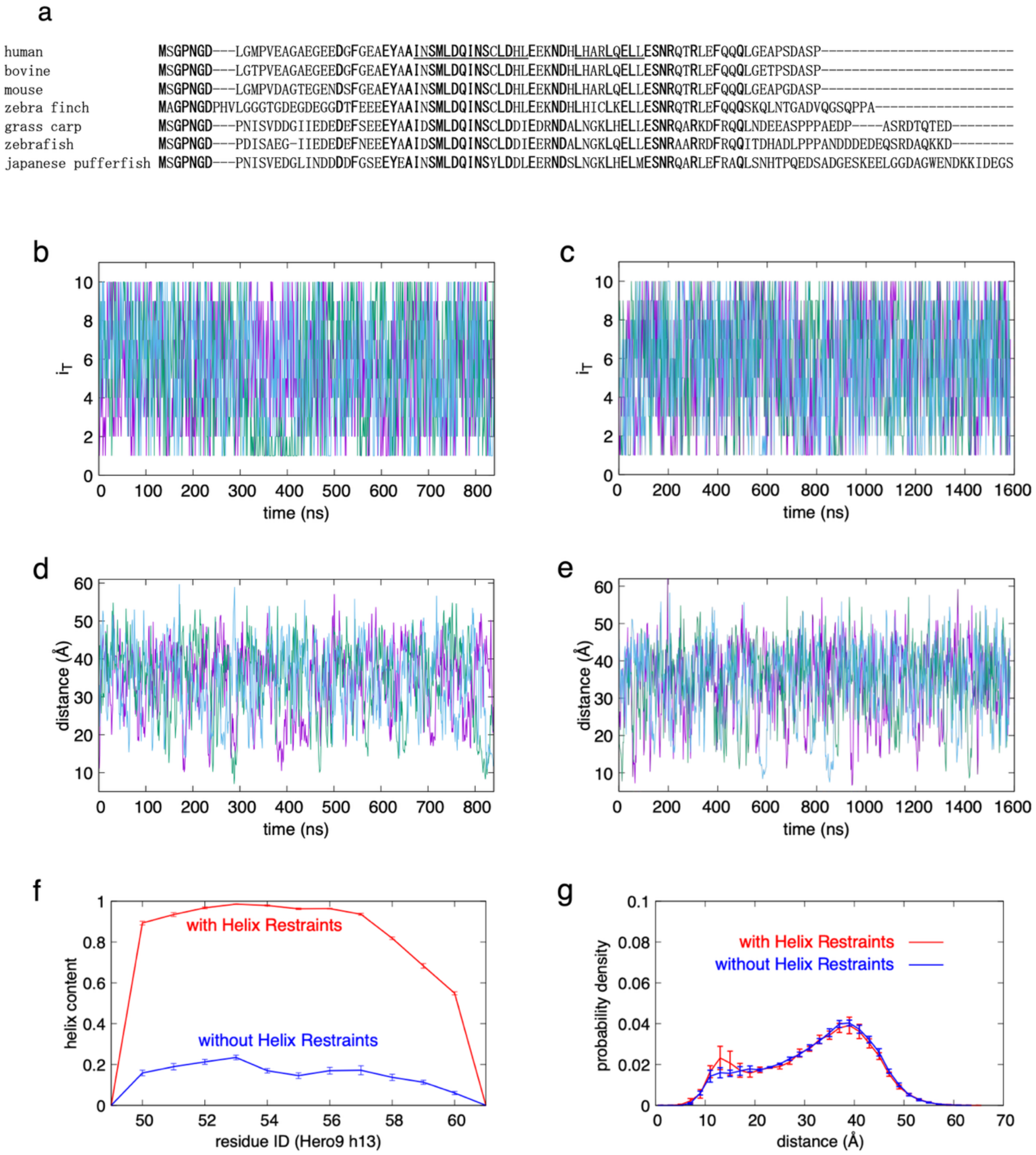


**Figure S16. Sequence conservation of Hero9 and gREST simulations of the Hero9 h13 and Q13 two-chain system.** (a) Multiple sequence alignment of human Hero9 and its homologs. ClustalW was used for alignment. Conserved residues are shown in Gothic, and two potential amphipathic helices in human Hero9 are underlined. (b-g) The gREST MD results of the two-chain systems of Hero9 h13 and Q13. (b,c) Solute-temperature ID time courses of replica 2 (magenta), 5 (green), and 9 (cyan) in the gREST MD with (b) and without (c) dihedral-angle restraints to maintain the helical structure of Hero9 h13. (d,e) The COM distance time courses of replica 2 (magenta), 5 (green), and 9 (cyan) with (b) and without (c) dihedral-angle restraints to maintain the helical structure of Hero9 h13. (f) Per-residue α-helical content in Hero9 h13 at 300 K. Residues are numbered according to their positions in the full-length Hero9. (g) Distributions of the COM distance at 300 K.

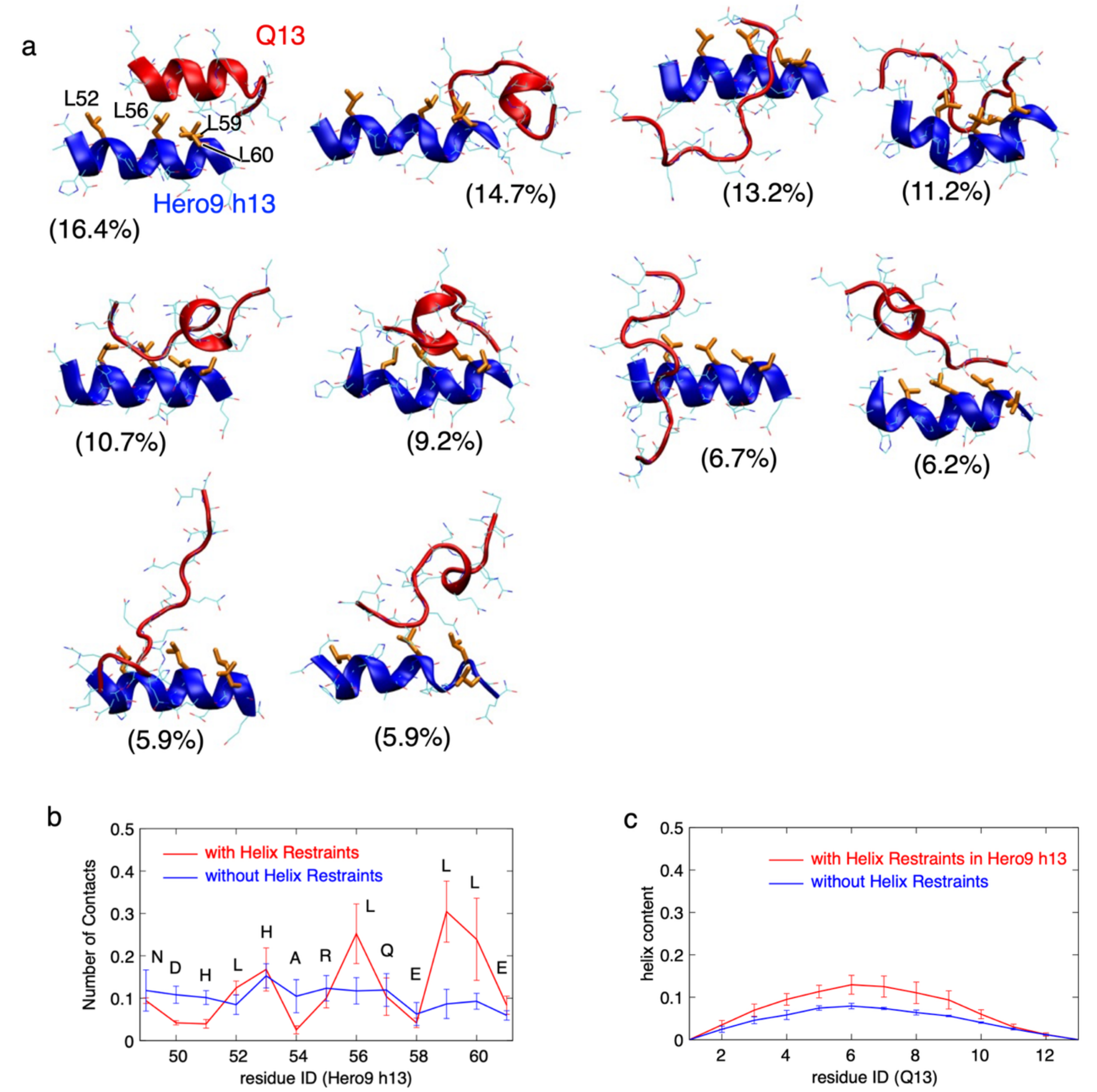


**Figure S17. Inter-chain interaction of the amphipathic helix in Hero9 from gREST 300-K simulations.** (a) Representative conformations of Hero9 h13 and Q13 contacting each other, observed in the gREST 300-K trajectory of the two-chain system with the backbone dihedral-angle restraints to maintain the helical structure of Hero9 h13. Centroid conformers of 10 clusters obtained by k-means clustering of $C^{\alpha}$-atom coordinates of conformers with more than 5 inter-chain inter-residue contacts are shown. Hero9 h13 and Q13 are colored in blue and red, respectively. Leu side chains are colored in orange. The relative population of each cluster is shown in parentheses. (b) Average number of contacts with Gln residues in Q13, as a function of the residue index of Hero9 h13. These data were obtained with (red) and without (blue) the dihedral-angle restraints to maintain the helical structure of Hero9 h13. Residues are numbered according to their positions in the full-length Hero9. Inter-residue contact was judged using the threshold distance = 4.5 Å between heavy atoms. The one-letter symbol of each amino acid residue is also given. (c) The helical content as a function of the residue index of Q13, evaluated with (red) and without (blue) the dihedral-angle restraints to maintain the helical structure of Hero9 h13.

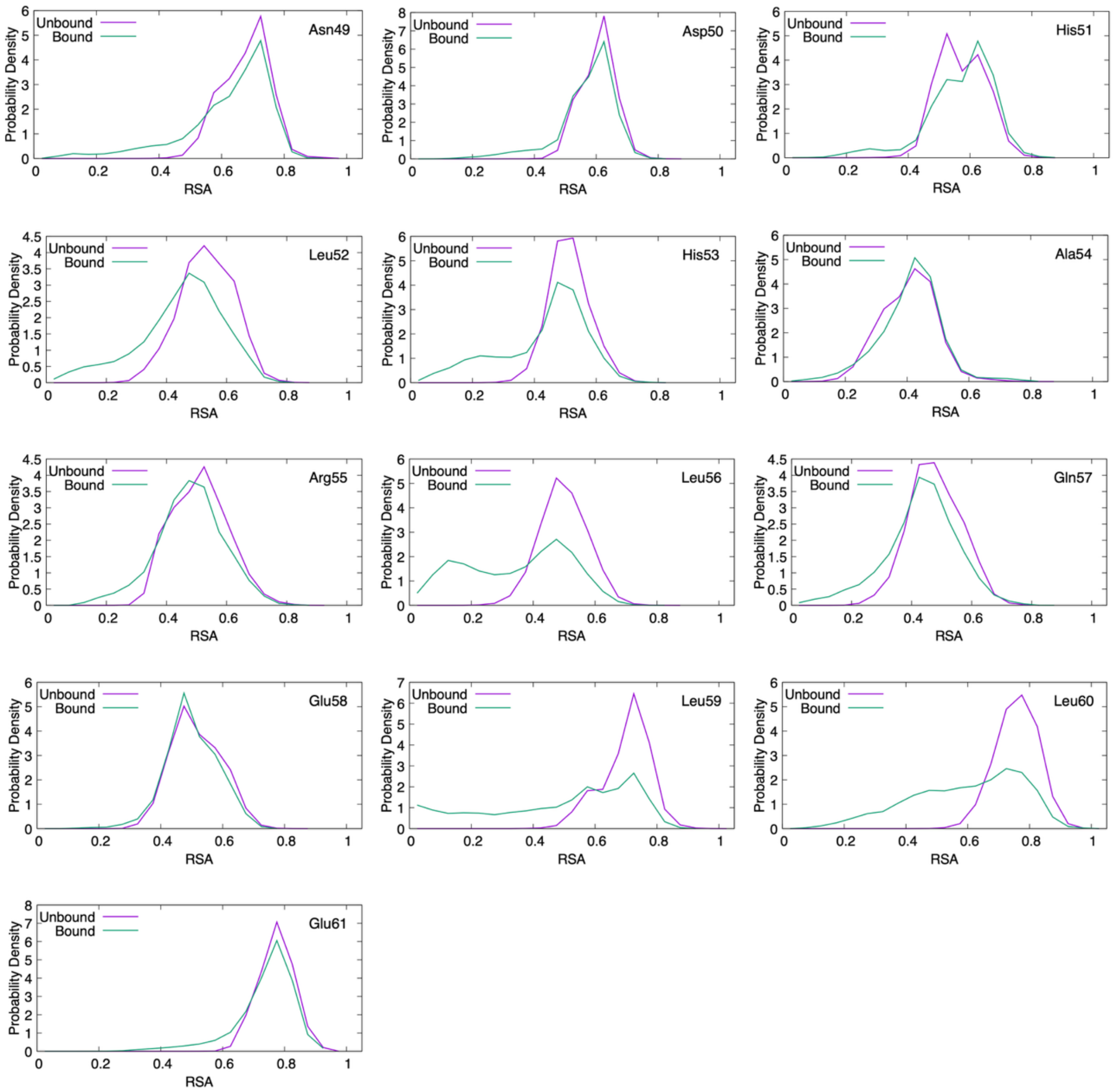


**Figure S18. Distributions of the relative solvent accessibility (RSA) of each residue in Hero9 h13 (with dihedral-angle restraints to maintain the helix) that is bound (green) to Q13 or not (magenta), at 300 K.** We judged two chains as bound if the distance between at least one pair of heavy atoms is shorter than 4.5 Å, and as unbound if any pair of heavy atoms is distant by more than 8.0 Å. RSA was calculated using the normalization factors proposed in [16]. Residues are numbered according to their positions in the full-length Hero9.

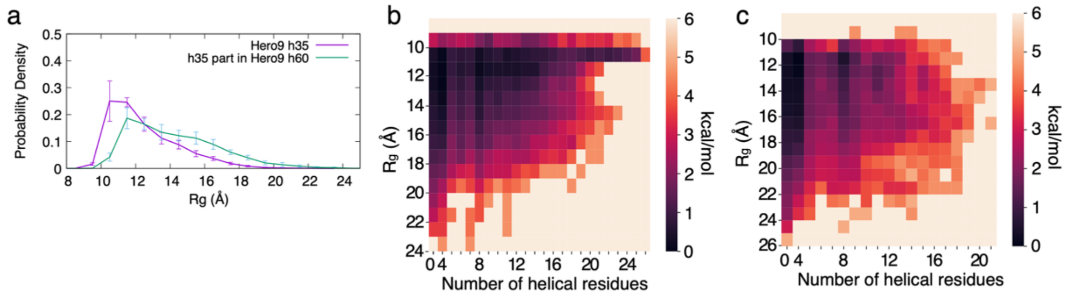


**Figure S19. Conformational compactness of Hero9 h35 and the Hero9-h35 region in Hero9 h60 evaluated from gREST trajectories at 300 K.** (a) Distributions of the radius of gyration (Rg). (b,c) Two-dimensional distribution maps for Hero9 h35 (b) and the Hero9-h35 region in Hero9 h60 (c), plotted along Rg and the number of residues in helices as the reaction coordinates. Maps are colored using a free-energy scale in kcal/mol.

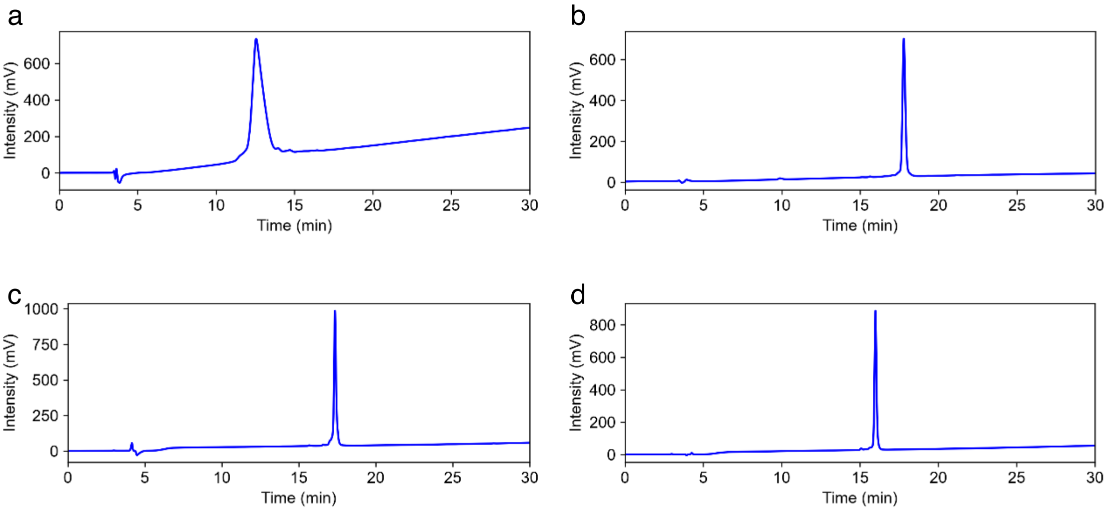


**Figure S20. HPLC traces of Hero-derived peptides.** (a) Hero11 h37 from a linear gradient of 5 to 35% acetonitrile/water (0.1 % TFA), (b) Hero9 h35 from a linear gradient of 25 to 55% acetonitrile/water (0.1 % TFA), (c) Hero7 N30 from a linear gradient of 1 to 31% acetonitrile/water (0.1 % TFA), (d) Hero7 C30 from a linear gradient of 5 to 35% acetonitrile/water (0.1 % TFA). All traces were obtained using UV absorbance at 215 nm.

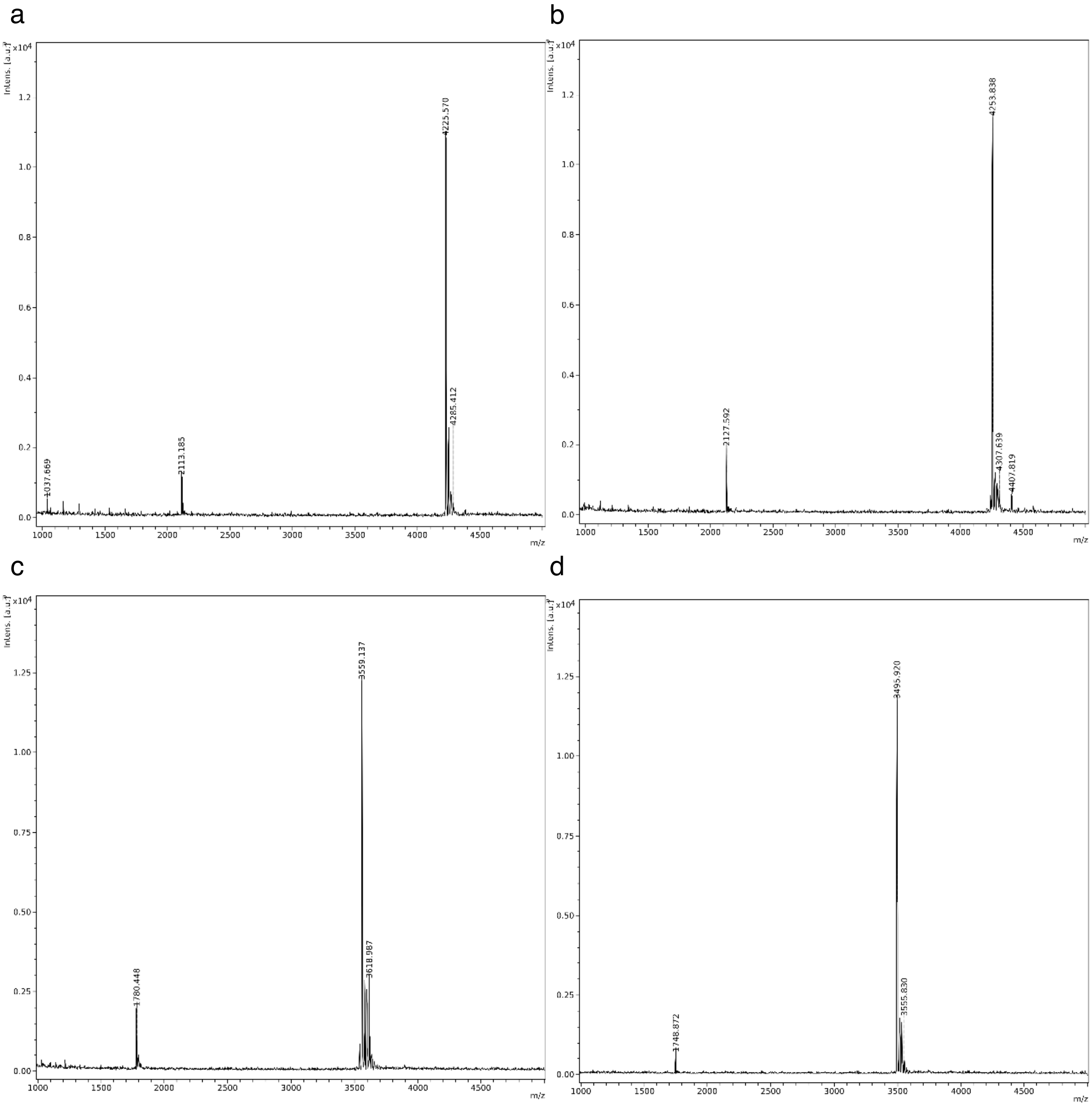


**Figure S21. MALDI-TOF MS spectra of Hero-derived peptides.** (a) Hero11 h37, Calculated mass = 4225.5Da, Observed mass = 4225.6 Da, (b) Hero9 h35, Calculated mass = 4253.1 Da, Observed mass = 4253.8 Da, (c) Hero7 N30, Calculated mass = 3558.9 Da, Observed mass = 3559.1 Da, (d) Hero7 C30, Calculated mass = 3495.9 Da, Observed mass = 3495.9 Da
